# Cerebellar shaping of motor cortical preparatory states underlies predictive control of movement

**DOI:** 10.64898/2026.12.10.772963

**Authors:** Nirvik Sinha, Ran Harel, Julius P.A. Dewald, Martin P. Nawrot, Jonathan Kadmon, Yifat Prut

## Abstract

Predicting motor outcomes is a fundamental capacity of the brain that enables rapid, accurate movements despite delays in sensory feedback. Here we studied the role of the cerebellum in providing predictive signals to guide motor commands. We found that reversibly disrupting cerebellar output in monkeys performing delayed reaches misconfigured the motor cortical preparatory states, making them substantially less predictive of early-movement neural activity and initial reach kinematics. The impaired predictive link and the associated task performance improved only partially across repeated cerebellar block trials, indicating the inability of the spared motor circuitry to fully compensate for the loss of cerebellar signals. Remarkably, the deficits observed during cerebellar block were mostly explained by altered motor planning rather than later execution-related processes. A computational model revealed that to explain our findings, cerebellar output must contain task-informed signals that optimally organize the cortical preparatory states, thereby establishing the preparatory-to-movement link. Together, our results demonstrate an indispensable role of the cerebellum in shaping motor cortical planning and linking it with the subsequent motor output, thereby providing the foundations for predictive control of movements.

## Introduction

In 1939, Gordon Holmes described a patient with unilateral cerebellar damage who remarked, “The movements of my left (unaffected) arm are done subconsciously, but I have to think out each movement of the right (affected) arm. I come to a dead stop in turning and have to think before I start again” (Holmes 1939). This observation captures a fundamental property of skilled movement. Rather than relying solely on online control, the nervous system uses predictions to plan and guide upcoming actions, allowing movements to proceed rapidly and automatically despite delays in sensory feedback. The capacity for predictive control is markedly impaired in cerebellar patients, contributing to the poorly timed and uncoordinated movements that characterize cerebellar ataxia (Bastian, Martin et al. 1996, Bastian, Zackowski et al. 2000, Bastian 2006, Zimmet, Cao et al. 2020, Parrell, Kim et al. 2021). Classical theories propose that the cerebellum stores internal models of the motor system that support predictive, feedforward control of movement (Miall, Weir et al. 1993, Wolpert, Miall et al. 1998, Kawato 1999).

However, it is unclear where in the transformation from movement intention to motor output cerebellar predictions are incorporated. Hierarchical models of reaching separate the specification of the desired movement from low-level computations that account for limb dynamics. In these frameworks, cortical circuits specify a desired movement trajectory, whereas cerebellar internal models provide predictive signals that account for limb dynamics, helping translate the desired trajectory into appropriate motor commands (Kawato, Furukawa et al. 1987, Schweighofer, Arbib et al. 1998, Schweighofer, Spoelstra et al. 1998). Such an architecture places cerebellar predictive computations downstream of movement specification, during the transformation of desired movement trajectories into motor commands. Other studies emphasize their role during ongoing movement, with forward internal models that predict the sensory consequences of motor commands to support online corrections (Ebner and Pasalar 2008, Shadmehr and Krakauer 2008, Popa, Hewitt et al. 2012, Streng, Popa et al. 2017).

An alternative possibility is that cerebellar computations are incorporated earlier, into the cortical preparatory state itself, rather than acting downstream during movement. In the motor cortex, preparatory and movement-related population activity occupy largely distinct neural subspaces. Yet, they remain functionally linked: the preparatory state is thought to provide the initial condition from which subsequent movement-related neural dynamics unfold (Churchland, Cunningham et al. 2010, Shenoy, Kaufman et al. 2011, Shenoy, Sahani et al. 2013, Churchland and Cunningham 2014, Elsayed, Lara et al. 2016). Furthermore, trial-to-trial variability in the preparatory states predicts variability in the forthcoming movement (Churchland, Afshar et al. 2006, Afshar, Santhanam et al. 2011, Even-Chen, Sheffer et al. 2019). Likewise, experience-dependent expectations about forthcoming events are reflected in cortical preparatory activity (Michaels, Kashefi et al. 2025). Recent studies in mice have shown that cortico-cerebellar circuits are engaged during motor preparation and are required to maintain preparatory activity in the motor cortex (Gao, Davis et al. 2018, Chabrol, Blot et al. 2019, Zhu, Hasanbegović et al. 2023). In primates, cerebellar output likewise shapes cortical preparatory activity during motor adaptation (Israely, Ninou et al. 2025). These findings raise the possibility that cerebellar predictive signals do not simply modify an already formed motor command, but instead materially shape the preparatory state from which that command emerges, thereby effectively linking preparatory activity to the forthcoming motor output.

The above two possibilities of cerebellar signals acting either during cortical preparation or predominantly downstream of it imply distinct functional roles in motor control. If cerebellar predictions are incorporated into cortical preparatory states, they should contribute information about the forthcoming movement. Disrupting cerebellar output would therefore be expected to misconfigure the preparatory population structure and weaken its trial-by-trial predictive relationship with subsequent movement-related activity and initial reach kinematics. By contrast, if cerebellar predictions act predominantly downstream of preparation, motor impairments could arise despite largely preserved preparatory organization, potentially through other mechanisms such as alterations in the preparation-to-movement transition, movement-related cortical activity, or its downstream translation into motor output.

Here, we examined these possibilities by reversibly disrupting cerebellar output while recording population activity from the contralateral sensorimotor cortex in monkeys performing delayed reaching movements. This perturbation produced marked impairments in the initial motor output. It was also associated with an increase in dimensionality and altered orientation of motor-cortical preparatory activity, along with a substantial weakening (∼30%) of its trial-by-trial predictive link with both early-movement activity and the initial reach kinematics. While the task success rate and preparatory-to-movement predictions improved over the first few cerebellar block trials, they soon plateaued at levels below those in the control condition, suggesting a limited capacity of the spared motor circuitry to compensate for the lost cerebellar signals. In contrast to the pronounced changes in preparatory activity, key features of the subsequent movement-related cortical dynamics were preserved.

Specifically, the neural transition from preparation to movement was delayed but retained a similar population structure. In addition, movement-period cortical activity remained similarly predictive of trial-to-trial variation in reach kinematics despite the impaired motor output.

Computational modelling suggested that to explain the observed misconfiguration of the cortical preparatory states under cerebellar block, cerebellar output needs to include task-informed signals which organize preparatory dynamics toward movement-appropriate initial states, in addition to corrective signals that stabilize these states against deviations.

Together, these findings provide causal evidence that cerebellar predictions are essential for organizing cortical preparatory activity within a compact, appropriately oriented subspace, thereby linking preparation to subsequent motor output. This establishes a neural mechanism for feedforward control of movement.

## Results

### Cerebellar block impairs feedforward behavior

Two adult monkeys (monkeys N and T; *Macaca fascicularis*) were trained to perform an instructed-delay center-out reaching task on a vertical touchscreen (Fig. 1a and b). Trials were performed either under control conditions or while cerebellar output to the motor cortex was reversibly blocked (Fig. 1c) (Nashef, Cohen et al. 2019, Sinha, Israely et al. 2025).

**Fig. 1.**
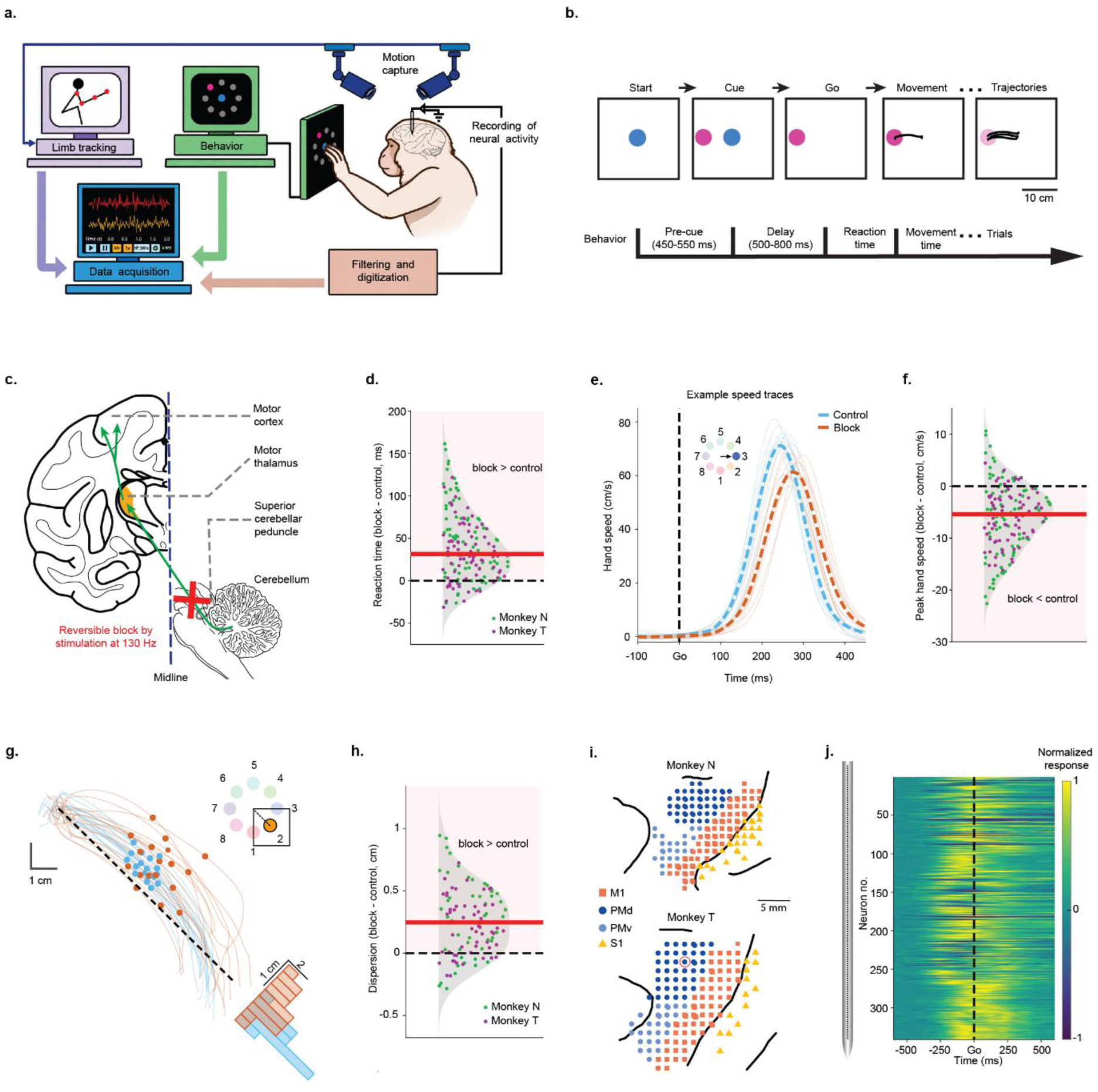
Experimental paradigm and effects of cerebellar block on behavior. **a,** Experimental setup. Monkeys performed the reaching task on a vertical touchscreen while limb kinematics were tracked, and neural activity was recorded from the contralateral sensorimotor cortex. **b,** Trial sequence. After the monkey held at the central target, one of eight peripheral targets appeared (cue). Following a variable delay, disappearance of the central target (go) instructed the monkey to initiate reaching. **c,** Cerebellar output to the contralateral motor cortex was reversibly disrupted by high-frequency stimulation (130 Hz) of the superior cerebellar peduncle. **d,** Session-wise block − control differences in reaction time. Red lines indicate the median across sessions and the dashed line indicates no change. **e,** Single session example of go-aligned hand-speed profiles for reaches to target 3 (highlighted in the inset) in monkey T during control (blue) and cerebellar block (orange), *n* = 10 randomly selected trials per condition; thick dashed lines indicate median profiles, Gaussian-smoothed with a 50-ms window for visualization. **f,** Same as in **d**, but for peak hand speed. **g,** Example hand trajectories for trials to target 2 (highlighted in the upper right inset) taken from monkey T during control (blue) and cerebellar block (orange); circles indicate hand position at peak speed, and the lower right inset shows the distribution of Euclidean distances from the condition median (*n* = 18 trials each). Histogram bar heights are proportional to the number of trials in each distance bin. Trials were matched for peak hand speed between conditions (see Methods). **h,** Session-wise block − control difference in dispersion of hand position at peak speed. Conventions as in **d**. **i,** Cortical maps showing recording locations in monkeys N and T. Symbols indicate sites classified as primary motor cortex (M1), dorsal premotor cortex (PMd), ventral premotor cortex (PMv) or primary somatosensory cortex (S1). **j,** Left, schematic of the 128-channel linear probe used to record neural activity from an example shoulder-related PMd site indicated by the red circle in the cortical map of Monkey T in **i**. Right, depth-ordered, go-aligned activity of neurons recorded simultaneously from the probe during control trials. Each row represents one neuron and shows its trial-averaged firing-rate response, pooled across reach targets. Activity was baseline-subtracted relative to the pre-cue period (−200 to 0 ms) and normalized to each neuron’s response range. The dashed line indicates the go signal. For **d**, **f** and **h** session counts were as follows: monkey N, *n* = 82; monkey T, *n* = 83.

Cerebellar block produced significant behavioral impairments. First, the success rate was reduced by 16.0 ± 1.0 and 15.7 ± 1.2 percentage points in monkeys N and T, respectively (p < 0.001). Second, reaction time was increased by 17.2 ± 3.8% and 16.7 ± 2.4% (p < 0.001; Fig. 1d and Supplementary Fig. 1a). This RT increase persisted during longer cue-to-go delays (condition × delay-bin interaction: F(17, 48218.0) = 0.83, p = 0.654; Extended Data Fig. 1), indicating a general impairment that was not resolved even when animals had longer time to plan subsequent movements. Third, cerebellar block also decreased peak hand speed by 6.4 ± 1.2% and 8.3 ± 1.0% (p < 0.001; Fig. 1e, f and Supplementary Fig. 1b).

Since peak hand speed occurred early in the reach (median of 136.7 ms after movement onset), its reduction indicates impaired initial motor output, before feedback played a major role. In addition, although slower movements would generally be expected to improve movement precision (Fitts 1954, Schmidt, Zelaznik et al. 1979), cerebellar block increased the variability of initial reach kinematics, as evidenced by increased coefficient of variation of peak speed (+4.7 ± 1.7% and +6.0 ± 1.6%, p < 0.001; Supplementary Fig. 1c) and greater dispersion of hand position at peak speed (+19.8 ± 5.3% and +15.7 ± 4.3%, p < 0.001; Fig. 1g, h and Supplementary Fig. 1d). Together, these results show that blocking cerebellar signals in this task led to significant impairments in well-trained ballistic movements, particularly during the early (feedforward) phase of movement.

### Cerebellar block misconfigures the structure of preparatory activity in the motor cortex

Current views propose that preparatory activity in the motor cortex regulates the early phase of movement by setting an initial neural state from which movement-related activity unfolds (Churchland, Cunningham et al. 2010, Shenoy, Kaufman et al. 2011, Shenoy, Sahani et al. 2013, Churchland and Cunningham 2014). Therefore, the impairments in initial motor output observed during cerebellar block may be due to impaired motor preparation during the instructed delay between target cue onset and the go signal. Alternatively (or in parallel), the neural activity that generates the preparatory states may remain largely intact, while the subsequent neural processes that translate these states into movement-related activity and motor output are impaired. To test these possibilities, we recorded neural activity from the sensorimotor cortex while the monkeys performed the task (Fig. 1i and j). Consistent with our previous findings (Israely, Ninou et al. 2025), cerebellar block attenuated task-related preparatory firing-rate modulation in the motor cortex as quantified by the mean over the 500 ms preceding the go signal (reduction of 1.3 ± 0.2 and 1.5 ± 0.1 z-score units in monkeys N and T, p < 0.001; Fig. 2a, b and Supplementary Fig. 2a), but not in the primary somatosensory cortex (p = 0.581; Supplementary Fig. 2b).

**Fig. 2.**
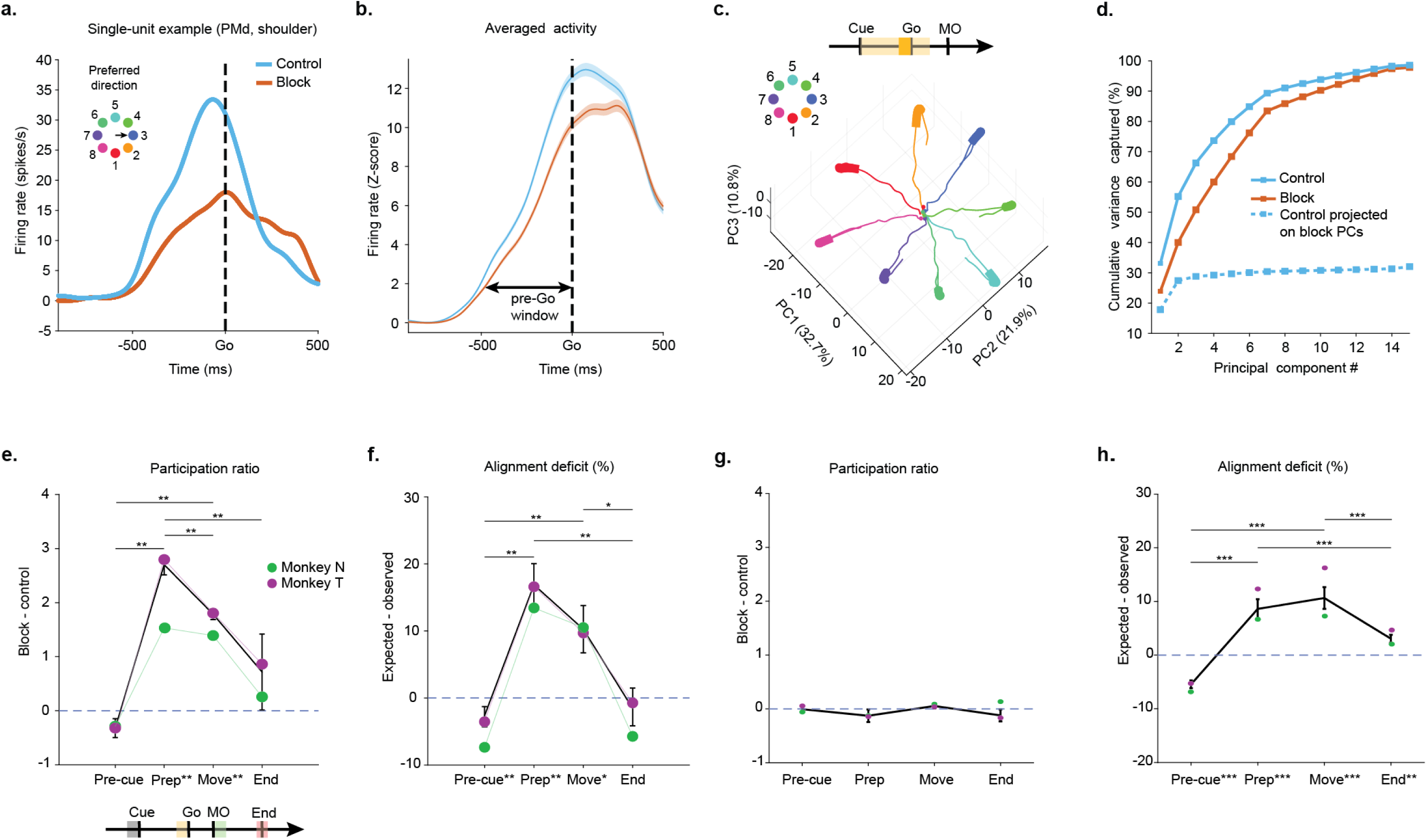
Cerebellar block disrupts the motor-cortical population structure. **a,** An example of activity of a directionally tuned PMd neuron. Activity was go-aligned and averaged across trials to the preferred direction (target 3 ± 1, see inset) during control (blue) and cerebellar block (orange); *n* = 72 trials for each. **b,** Median normalized firing rate across all directionally tuned motor cortical neurons pooled across both monkeys, further Gaussian-smoothed with a 50-ms window solely for visualization. Shading denotes s.e.; the arrow indicates the −500-to-0-ms pre-go window used for statistical comparison. Neuron counts for M1 + PM were *n* = 662 and 2,465 in monkeys N and T, respectively. **c,** Target-averaged motor cortical population trajectories calculated during -750 to +200 ms around the go signal during control for monkey T, projected onto the first three principal components (PCs). Colors indicate the eight reach targets. Thick segments of plotted trajectories indicate the final 100 ms of the pre-go epoch used to define the PCs (illustrated above). Axis labels indicate the variance explained by each PC. Activity outside the pre-go epoch used to define the PCs was projected onto these PCs solely for visualization while preparatory dimensionality and alignment were quantified exclusively using activity within the final 100-ms pre-go window. **d,** Cumulative variance explained during the pre-go epoch. Solid curves show variance explained by condition-specific PCs for control and cerebellar block; the dashed blue curve shows control variance captured by the block PCs. **e,** Block − control difference in effective dimensionality, quantified using participation ratio, across trial epochs. **f,** Alignment deficit (expected − observed alignment) across the same epochs as in **e**; positive values indicate greater control-to-block misalignment than expected. In **e** and **f**, error bars indicate s.d. across trial-balanced resamples from the data pooled across both monkeys; green and purple circles show medians for monkeys N and T, respectively. Asterisks appended to epoch labels indicate comparisons against zero, and horizontal bars indicate pairwise comparisons between epochs. Only significant comparisons are shown. Statistical comparisons used two-sided resampling tests with Benjamini–Hochberg correction. Neuron counts for **c–f** were *n* = 1,048 and 3,824 motor cortical neurons from monkeys N and T, respectively. **g,** Median block − control difference in effective dimensionality across sessions, quantified using the participation ratio, after subtracting the corresponding target-averaged activity from each trial. **h,** Median alignment deficit (expected − observed alignment) of the trial residual population activity across sessions; positive values indicate greater control-to-block misalignment than expected. In **g** and **h**, error bars indicate s.e.; green and purple circles show median estimates for monkeys N and T, respectively (*n* = 11 and 14 sessions). Residual alignment deficit varied significantly across epochs (Friedman test: *χ*^2^(3) = 56.35, p < 0.001), whereas for residual dimensionality no significant across-epoch difference was detected (Friedman test: *χ*^2^(3) = 2.75, p = 0.432). Asterisks appended to epoch labels indicate comparisons against zero, and horizontal bars indicate pairwise comparisons between epochs. Statistical comparisons used two-sided paired tests with Benjamini–Hochberg correction. Only significant comparisons are shown. In **e–h,** dashed lines indicate zero. *p < 0.05; **p < 0.01; ***p < 0.001; MO: Movement onset. M1: Primary motor cortex; PMd: dorsal premotor cortex.

We next tested whether the suppression of preparatory firing during cerebellar block was accompanied by changes in the organization of preparatory population activity, whose structure is known to carry task-relevant information in the motor cortex (Afshar, Santhanam et al. 2011, Churchland, Cunningham et al. 2012, Shenoy, Sahani et al. 2013, Kaufman, Churchland et al. 2014, Elsayed, Lara et al. 2016, Rouse and Schieber 2018, Russo, Bittner et al. 2018, Even-Chen, Sheffer et al. 2019). To this end, we first examined the target-dependent population structure by applying dimensionality reduction using principal component analysis (PCA) to the final 100 ms of pre-go target-averaged activity (Fig. 2c).

Cerebellar block increased preparatory dimensionality (Fig. 2d, solid curves), as reflected by a higher participation ratio (PR), a measure of effective dimensionality (block − control PR = 1.5 ± 0.3 and 2.8 ± 0.1 in monkeys N and T, respectively, p = 0.004). Moreover, the top 15 cerebellar block-derived PCs, which captured approximately 98% of the variance in cerebellar-block activity, captured only about one-third of the variance in control preparatory activity, indicating a pronounced misalignment of the preparatory subspace relative to control (Fig. 2d, dashed curve). We quantified this using an alignment index, defined as the fraction of control preparatory variance captured by the top 15 block PCs normalized by that captured by the top 15 control PCs (Elsayed, Lara et al. 2016). The observed alignment was significantly lower than that expected from 15-dimensional random subspaces derived from the full-trial control activity (Elsayed, Lara et al. 2016)(expected − observed alignment = 13.4 ± 3.8 and 16.6 ± 3.3 percentage points, p = 0.003). Across trial epochs, increased dimensionality and reduced alignment were largest during the pre-go period and remained significant but weaker during early movement; neither effect was evident before cue onset or at movement end (Fig. 2e, f and Supplementary Fig. 3a, b). Pre-cue alignment was instead higher than expected.

Next we attempted to identify the changes in population structure that led to the control-to-block misalignment. The alignment index was calculated based on target-averaged activity. However, target averaging isolates population structure associated with reach direction but removes within-target trial-to-trial variation. These firing variations may in fact encode uninstructed behavioral variables (e.g., speed or endpoint accuracy), particularly during preparation (di Pellegrino and Wise 1993, Churchland, Afshar et al. 2006, Afshar, Santhanam et al. 2011, Even-Chen, Sheffer et al. 2019). We therefore recalculated the alignment index in a session-by-session manner using the single-trial activity of simultaneously recorded neurons after subtracting the corresponding target-averaged activity from each trial. Although the dimensionality of the trial residuals was unaffected by cerebellar block (Fig. 2g), the control-to-block misalignment persisted, indicating that it could not be explained by altered orientation of the target-dependent activity alone (Fig. 2h and Supplementary Fig. 4a). The misalignment also persisted after normalizing each neuron by its residual variance, demonstrating that cerebellar block altered the cross-neuron correlation structure (i.e., change in coordinated firing across neurons during the tested epoch) rather than merely reflecting heterogeneous changes in single-neuron variability (Supplementary Fig. 4b).

Together, these findings indicate that cerebellar block broadly disrupts the organization of motor-cortical preparatory activity, beyond suppressing firing rates. These changes encompass both target-dependent responses and the covariance structure of within-target trial-to-trial activity, consistent with cerebellar signals helping organize task-informed preparatory states.

### Cerebellar block impairs prediction of early-movement neural activity from preparatory states

Although preparatory and movement-related population activity in the motor cortex occupy largely orthogonal subspaces (Kaufman, Churchland et al. 2014, Elsayed, Lara et al. 2016, Churchland and Shenoy 2024), these epochs are functionally linked, such that movement-related activity can be predicted from the preceding preparatory state (Elsayed, Lara et al. 2016)(Fig. 3a). So far, we showed that cerebellar block misconfigured motor-cortical population activity, with the strongest effect during preparation. Despite the alterations in their structure, the trial-by-trial relationship between preparatory and movement-related activity could nevertheless remain intact. We therefore asked whether preparatory states could still predict subsequent early-movement activity. To answer this question, for each session and condition, we extracted epoch-specific PCs explaining at least 75% of the variance in preparatory (100 ms preceding the go signal) and early-movement (100 ms following movement onset) activity. We then used linear regression to predict early-movement states from the preceding preparatory states (Fig. 3b). Under control conditions, preparatory activity predicted early-movement activity with cross-validated R^2^ of 0.14 ± 0.02 and 0.13 ± 0.02 in monkeys N and T, respectively. However, cerebellar block substantially reduced predictive R^2^ by 43.6 ± 11.8% and 29.6 ± 5.7% (p < 0.001, Fig. 3c). Since cerebellar block increased preparatory dimensionality, we repeated the analysis after matching the number of PCs between control and cerebellar block within each epoch. The reduction in predictive performance persisted (Supplementary Fig. 5a), indicating that the effect was not explained by differences in the number of PCs used. These results suggest that cerebellar block not only altered the preparatory states but also impaired their ability to predict the subsequent early-movement states.

**Fig. 3.**
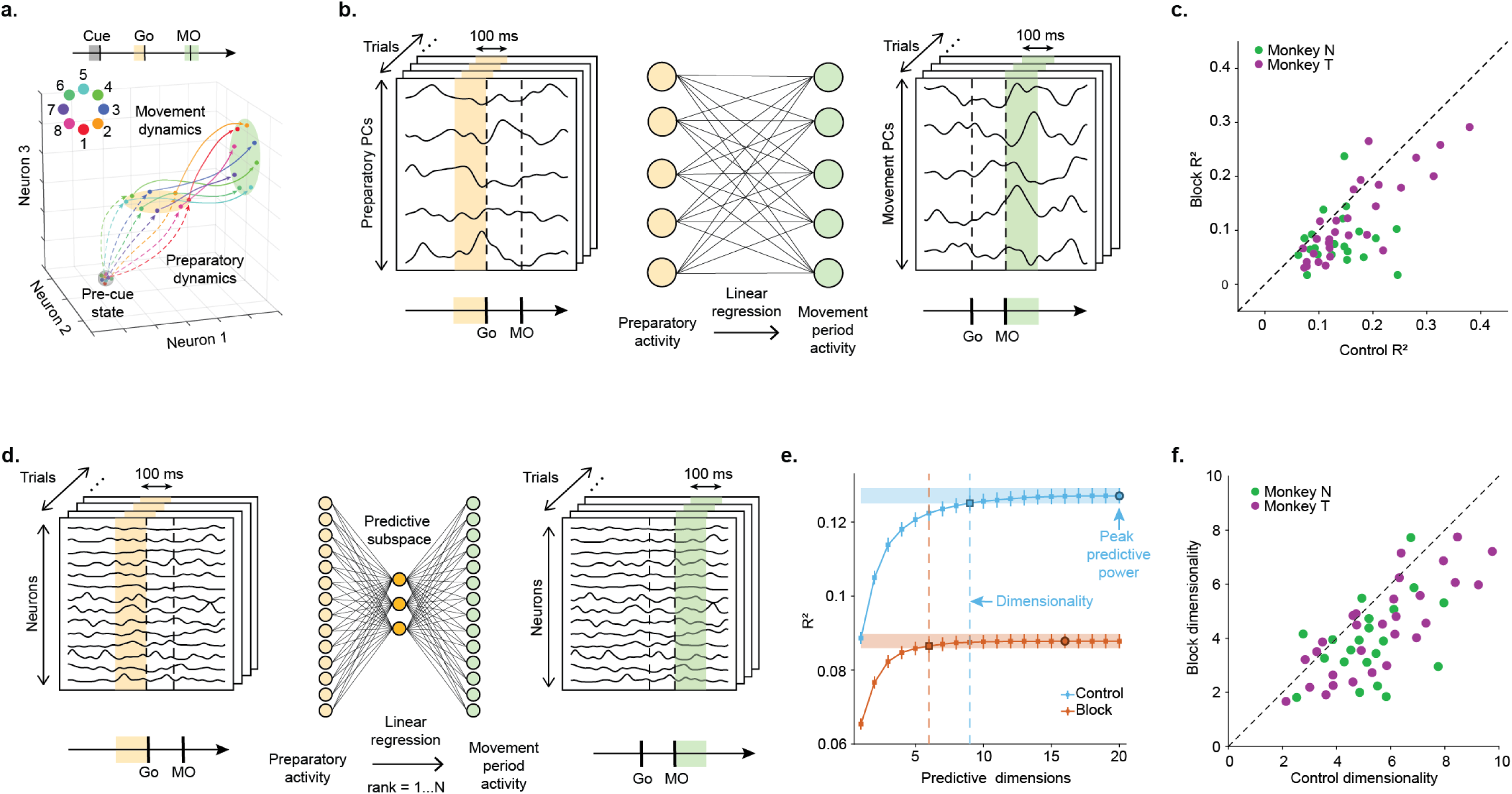
Cerebellar block weakens prediction of early-movement activity from preparatory states. **a,** Schematic of reorganization of target-related population dynamics from preparation to movement in the motor cortex, showing orthogonal yet linked preparatory (yellow) and movement (green) subspaces. **b,** Single-trial activity was projected onto epoch-specific principal-component (PC) spaces retaining at least 75% of the variance (left: preparatory period matrices, right: early-movement period matrices). Activity was averaged over the highlighted 100-ms windows immediately preceding the go signal (yellow) and following movement onset (green). Early-movement activity was then predicted from the preceding preparatory state using cross-validated ridge regression (middle). **c,** Cross-validated R² during control versus cerebellar block for individual sessions. The noise-floor R² was −0.13 ± 0.01 during both control and cerebellar block (median ± s.e. across sessions). **d,** Illustration of the reduced-rank regression (RRR) procedure used to identify optimally oriented dimensions of preparatory activity predictive of early-movement activity using the full neural population. Time windows as in **b**. **e,** Cross-validated R² as a function of predictive dimensionality for an example session during control (blue) and cerebellar block (orange). Points and error bars show mean ± s.e. across cross-validation repeats. Shaded bands indicate ±1 s.e. around peak predictive performance; dashed vertical lines and squares indicate the predictive dimensionality defined by the one-standard-error criterion, and circles indicate peak predictive performance. **f,** Predictive dimensionality during control versus cerebellar block across sessions. In **c**, **f**, green and purple circles indicate monkeys N and T, respectively (*n* = 21 and 29 sessions); dashed lines indicate unity. MO: Movement onset.

The increased dimensionality of preparatory activity and its reduced predictive relationship with early-movement activity during cerebellar block could reflect the addition of high-dimensional noise. However, our analysis using the leading PCs might also have missed predictive information carried by lower-variance dimensions. We therefore used reduced-rank regression on the full neural data to determine how many dimensions of preparatory activity were predictive of early-movement activity (Semedo, Zandvakili et al. 2019, Semedo, Gokcen et al. 2020)(Fig. 3d). Predictive performance reached its asymptote at a lower rank during cerebellar block (reduction of 21.2 ± 6.2% and 21.8 ± 4.8% in monkeys N and T, respectively, p < 0.001; Fig. 3e and f) and the maximum predictive R² was also lower than in control (reduction of 20.9 ± 9.0% and 27.5 ± 6.3% in monkeys N and T, respectively, p < 0.001; Supplementary Fig. 5b). Thus, despite increasing the overall dimensionality of preparatory activity, cerebellar block reduced both the dimensionality and predictive power of the movement-predictive subspace within the preparatory activity as quantified by reduced rank regression.

### Cerebellar block impairs prediction of initial reach kinematics from preparatory states

So far, we have shown that cerebellar block impairs the predictive link between preparatory and early-movement neural states. However, this impairment could reflect behaviorally irrelevant movement-period neural activity or degeneracy in movement-related representations, whereby different neural states produce similar motor outputs. Therefore, we next looked for a behavioral correlate of this impaired neural relationship by asking whether it was accompanied by reduced prediction of feedforward kinematics. Specifically, we examined two kinematic features of the initial movement: the peak hand speed and its associated spatial position (Messier and Kalaska 1999, Even-Chen, Sheffer et al. 2019). For predicting hand position, we first identified a two-dimensional neural spatial plane aligned with target coordinates from the leading target-averaged preparatory PCs explaining at least 95% of the variance, following the approach of Even-Chen et al. (Even-Chen, Sheffer et al. 2019). We then used single-trial preparatory activity projected onto this plane to predict hand position at peak speed (Fig. 4a). Cerebellar block reduced predictive R² by 40.4 ± 10.1% and 21.0 ± 7.2% in monkeys N and T, respectively (p < 0.001; Fig. 4b). This deficit persisted when prediction was performed separately within each target (reduction of 24.5 ± 8.9% and 35.8 ± 5.1%, p < 0.001; Fig. 4c and d), demonstrating impaired prediction of trial-to-trial variability in reach kinematics independently of target identity. For predicting peak hand speed, we used preparatory activity in the full neural space, with the regression weights defining a speed-predictive dimension. Cerebellar block reduced predictive R² by 34.8 ± 8.5% and 19.8 ± 8.6% (p < 0.001; Fig. 4e), with the deficit again persisting within targets (reduction of 26.1 ± 10.6% and 21.6 ± 8.7%, p = 0.014; Fig. 4f and g). Notably, this reduction was not accompanied by a reduction in the amount of preparatory population variance expressed along the speed-predictive dimension (p = 0.474; Extended Data Fig. 2a). Instead, the orientation of the speed-predictive dimension itself was altered during cerebellar block, with control and block dimensions showing lower-than-expected alignment (expected – observed alignment = 7.4 ± 5.2 and 20.7 ± 3.9 percentage points, p < 0.001; Extended Data Fig. 2b). Together, these findings demonstrate that cerebellar block weakens the trial- by-trial predictive relationship between preparatory activity and initial reach kinematics.

**Fig. 4.**
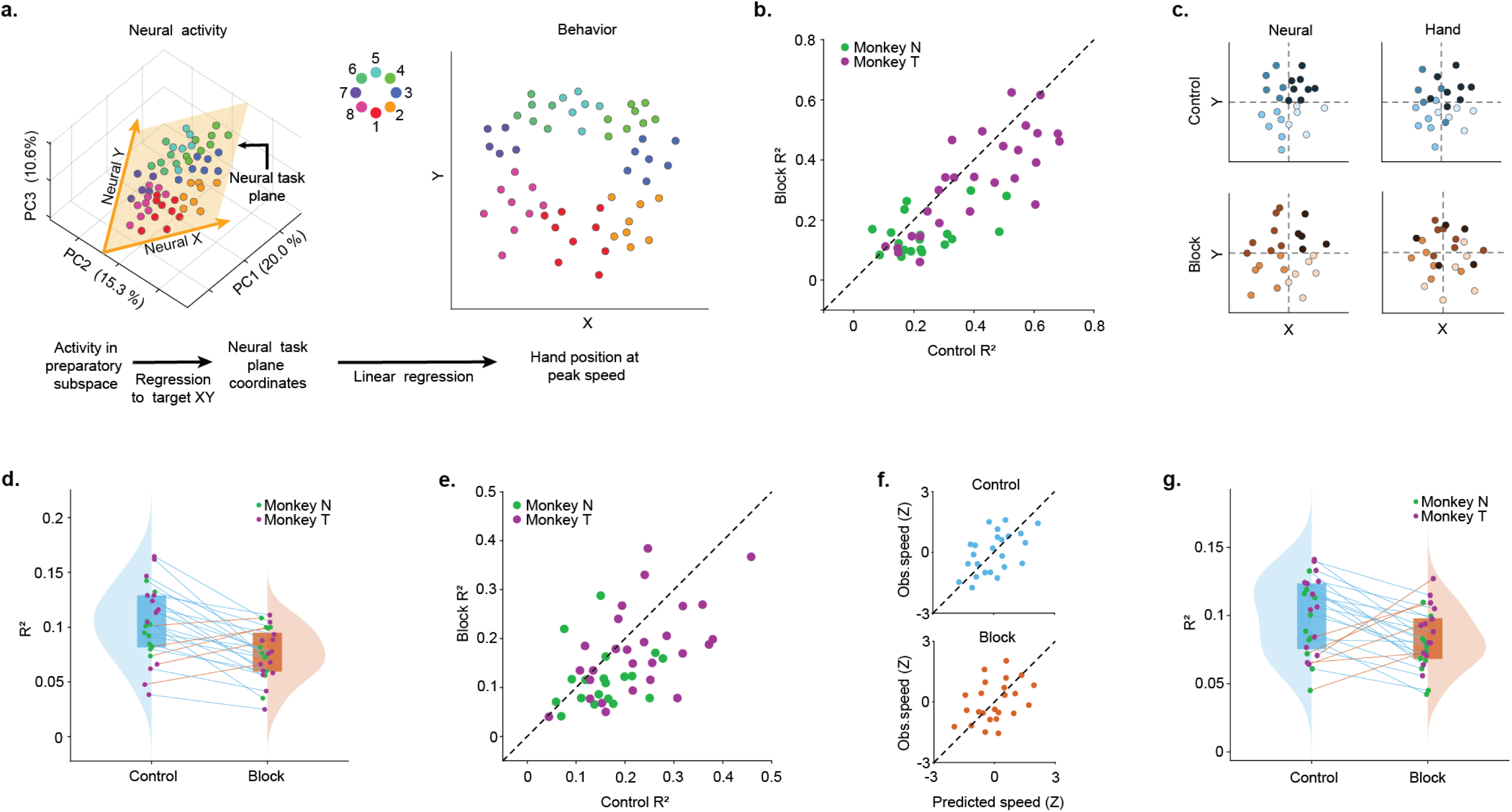
Cerebellar block weakens prediction of initial reach kinematics from preparatory activity. **a,** Illustration of the hand-position prediction analysis from one session during control in monkey T (*n* = 58 trials, 42 neurons). For the purposes of visualization, the neural task plane was identified only within the first three target-averaged preparatory PCs (unlike in the actual quantitative analyses that used PCs explaining at least 95% of the preparatory variance), and single-trial preparatory states were projected onto this plane and displayed in the three-dimensional PC space. The right panel shows hand position at peak speed projected onto the plane of the touchscreen (i.e., the behavioral task plane). Colors indicate reach targets. **b,** Cross-validated R² for prediction of hand position at peak speed from single-trial preparatory activity projected onto the two-dimensional neural spatial plane, during control versus cerebellar block across sessions. **c,** Illustrative example of the trial-to-trial correspondence between preparatory neural spatial-plane coordinates and hand position at peak speed for a single target (target 7, Monkey T) during control and cerebellar block trials within a single session (*n* = 24 trials per condition, 141 trials across all targets and 61 neurons for each condition). Within each condition, trials are shaded according to their quadrant in the neural task plane, with the same shades applied to the corresponding hand positions. The correspondence between neural and physical task-space locations was reduced during cerebellar block (control R² = 0.08; cerebellar-block R² = −0.01). **d,** Cross-validated R² for within-target prediction of hand position at peak speed, averaged across available targets, during control and cerebellar block. **e,** Cross-validated R² for prediction of peak hand speed from preparatory activity in the full neural space during control versus cerebellar block. **f,** Observed versus predicted peak hand speed for the same trials as in **c** (control R² = 0.15; cerebellar-block R² = 0.04); values are z-scored and dashed lines indicate unity. **g**, Cross-validated R² for within-target peak-speed prediction, averaged across available targets, during control and cerebellar block. In **b**, **e**, green and purple circles indicate individual sessions from monkeys N and T, respectively (*n* = 19 and 27 sessions), and dashed lines indicate unity. In **d** and **g**, points show session-level values from monkeys N and T (*n* = 11 and 14 sessions), orange lines indicate block > control and blue lines indicate control > block, shaded distributions show kernel-density estimates and rectangles indicate the interquartile range. Noise-floor R² values during both control and cerebellar block were −0.10 ± 0.01 for hand-position prediction pooled across targets (**b**), −0.41 ± 0.06 for within-target hand-position prediction (**d**), −0.11 ± 0.01 for peak-speed prediction pooled across targets (**e**), and −0.28 ± 0.03 for within-target peak-speed prediction (**g**) (median ± s.e. across sessions).

### Cortical mechanisms attempt to restore the predictive power of preparatory states in the absence of cerebellar signals

Owing to the block design of our task, the monkeys repeatedly performed movements under cerebellar block, potentially allowing compensatory mechanisms to improve performance across trials. Consistent with this, we found progressive slowing and an apparent partial improvement in success rate across the first few cerebellar-block trials, whereas during control sessions, peak speed and success rate remained stable across successive trials (Fig. 5a–d). We next tested whether the behavioral transition to a slower, seemingly more successful movement strategy was accompanied by improved preparatory-to-movement prediction at the neural level. Using the same prediction framework as before (i.e., linear regression of top PCs), we compared the mean prediction error of trials at the first two trial positions with that of two randomly selected, target-matched trials occurring after trial position 10 (Fig. 5e). Prediction error was higher during cerebellar block compared to control for both early and late trials, but this increase in prediction error was significantly greater for early trials (Fig. 5f; condition × trial-order interaction: F(1, 44.0) = 13.64, p < 0.001), indicating partial recovery of the preparatory-to-early-movement prediction with successive trials. In contrast, prediction of activity around peak hand speed from activity around movement onset showed no significant effect of condition, trial-order or their interaction (Supplementary Fig. 6a), indicating that the recovery was specific to the preparatory-to-movement prediction instead of representing a general improvement in all epochs with successive trials.

**Fig. 5.**
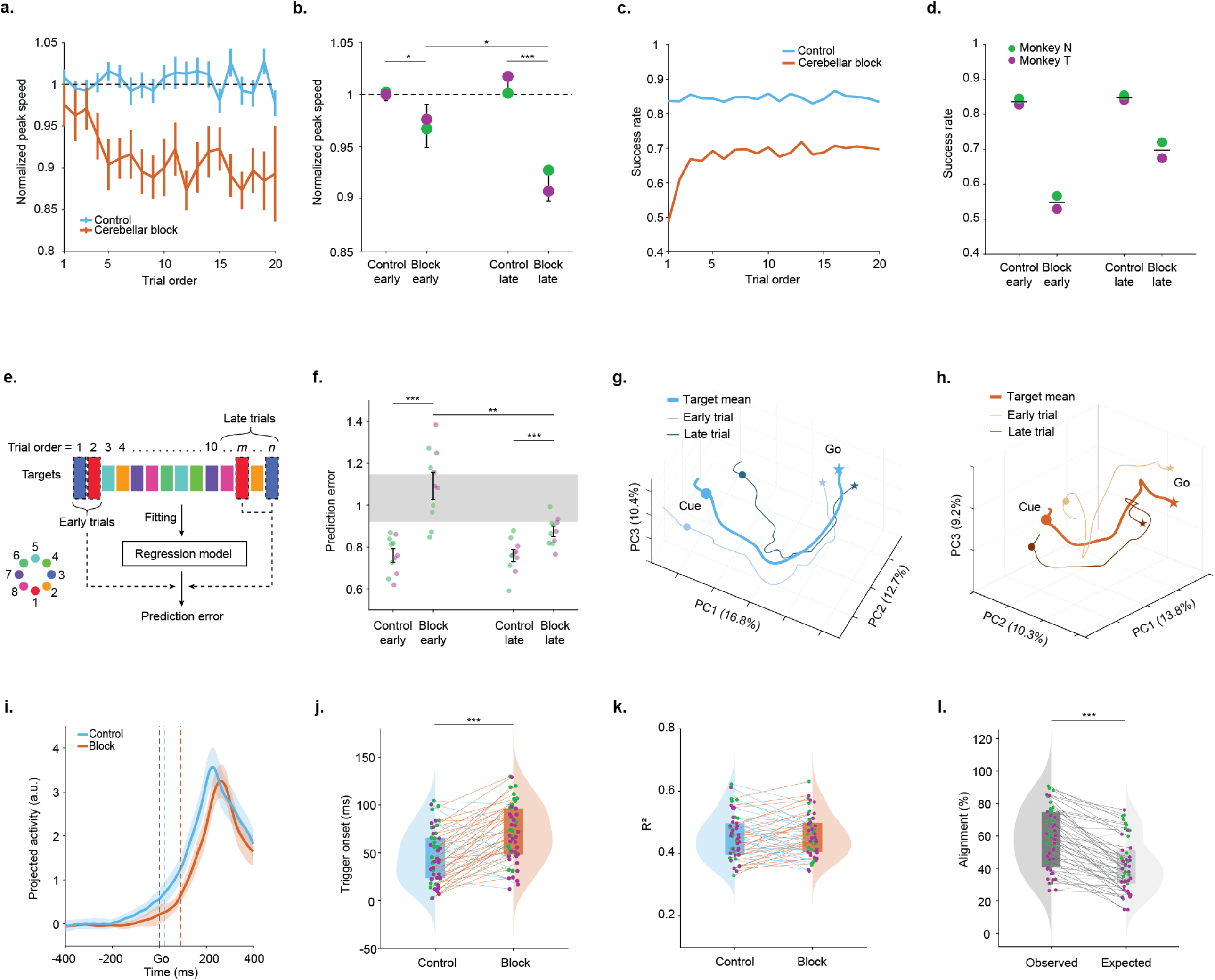
Behavioral and neural adaptations under cerebellar block and effect of cerebellar block on preparation-to-movement neural trigger. **a,** Median normalized peak hand speed across successive trial positions during control (blue) and cerebellar block (orange). Peak speed was normalized within each session and target to the mean of the first two control trials; error bars indicate s.e. **b,** Median normalized peak speed during early (trials 1–2) and late (trials 11–20) trials. Green and purple circles indicate monkey-specific medians across sessions and black error bars indicate s.e.; condition × trial-order interaction: F(1, 542.0) = 4.10, p = 0.043. **c,** Success rate across successive trial positions during control and cerebellar block. **d,** Success rate during the corresponding early and late trials. Analyses in **a–d** included n = 82 and 83 sessions from monkeys N and T, respectively. Black horizontal lines denote the median of the two monkeys. **e,** Schematic of the early-versus-late trial prediction analysis. Trials in a single session are represented by colored blocks with color corresponding to the presented target. For each condition, the first two trials (early trials) and two target-matched trials (*m* and *n*) occurring after trial 10 (late trials) were held out from ridge-regression fitting. The same preparatory-to-movement regression framework as depicted in Fig. 3b was then fitted using the remaining trials and applied to predict the early-movement activity of the held-out trials from their corresponding preparatory activity. Prediction error was then quantified for each of the held-out trials and compared across control and cerebellar-block conditions. **f,** Median preparatory-to-early-movement prediction error for held-out early and late trials during control and cerebellar block. Prediction error was normalized by the variance of the training responses; gray shading indicates the 95% confidence interval of chance-level prediction error obtained after permuting the correspondence between preparatory and early-movement states. *n* = 6 and 5 sessions for monkeys N and T, respectively; error bars show s.e. Horizontal bars in **b** and **f** indicate comparisons after Benjamini–Hochberg correction. Only significant comparisons are shown. **g, h,** Example preparatory-subspace trajectories for target 3 from −900 ms to 0 ms relative to the go signal during control (**g**) and cerebellar block (**h**), showing the target-specific reference mean together with held-out early- and late-trial trajectories. Circles and stars indicate cue and go times, respectively. Data from a single session from monkey T with 64 neurons and 18 trials for the examined target. **i,** Median population activity aligned on go signal and projected onto the trigger dimension during control (blue) and cerebellar block (orange) for one example session in monkey T (*n* = 67 trials, 41 neurons per condition). Median traces were smoothed with a 50-ms Gaussian window for visualization. Shading indicates s.e.; colored dashed lines indicate the median trigger-onset time in each condition and the black dashed line indicates the go signal. **j,** Trigger-onset time during control and cerebellar block. **k,** Cross-validated R² for prediction of reaction time from trigger-onset time. Noise-floor R² was −0.09 ± 0.003 during both control and cerebellar block (median ± s.e. across sessions). **l,** Observed versus expected alignment between the control and cerebellar-block trigger dimensions. In **j** and **k** green and purple circles indicate individual sessions from monkeys N and T, respectively (*n* = 21 and 29 sessions); lines connect paired condition values, with line color indicating the condition with the higher value, shaded distributions show kernel-density estimates and rectangles indicate the interquartile range. In **l,** the same conventions are followed but for observed versus expected alignment. Horizontal bars in **j–l** indicate pairwise comparisons. Only significant comparisons are shown. *p < 0.05, **p < 0.01, ***p < 0.001.

To test whether these behavioral and neural changes were associated with changes in preparatory dynamics, we next examined the convergence of single-trial neural activity toward target-specific reference states during the preparatory period (control: Fig. 5g; cerebellar block: Fig. 5h). For each trial, convergence was quantified as the reduction in distance from the corresponding target-specific mean state between the pre-cue and pre-go periods. Relative to control, neural trajectories converged less to the mean pre-go state during cerebellar block, with a larger deficit for early than late trials (condition × trial-order interaction: F(1, 30.0) = 5.36, p = 0.028; Supplementary Fig. 6b). In contrast, analogous convergence during the movement period showed no detectable effects of condition, trial order or their interaction (Supplementary Fig. 6c). These results suggest that following disruption of cerebellar signals, there is a partial recovery of the preparatory-to-movement predictability along with an improved preparatory-state convergence over the first few trials. At the same time, the behavior transitions to a slower, apparently more successful strategy. As cerebellar signals remain disrupted during these trials, the rapid but partial recovery is likely to reflect compensatory cortical mechanisms.

### Cerebellar block affects the timing but not the structure of the preparation-to-movement neural trigger

Although cerebellar block disrupted motor preparation, the behavioral impairments and weakened preparatory-to-movement prediction could also reflect changes in processes downstream of preparation. In particular, the prolonged reaction times raised the possibility that the neural transition from preparation to movement was affected. Movement initiation is preceded by a movement-direction-invariant motor cortical signal (i.e., a neural trigger) whose timing predicts reaction time (Kaufman, Seely et al. 2016). We identified the neural trigger by training a linear classifier to distinguish pre- from peri-movement population activity, with the classifier weights defining the trigger dimension (Kaufman, Seely et al. 2016, Ames, Ryu et al. 2019). Classification accuracy did not differ significantly between conditions (p = 0.478; Extended Data Fig. 3a), indicating that the pre- and peri-movement states remained similarly separable across conditions. Cerebellar block delayed trigger onset by 28.9 ± 6.5 ms and 24.2 ± 9.0 ms in monkeys N and T, respectively (p < 0.001; Fig. 5i and j), with no significant change in the strength of the trial-by-trial relationship between trigger-onset time and reaction time (p = 0.696; Fig. 5k). We also found an above-chance alignment between the control and block trigger dimensions (20.1 ± 3.6 and 13.3 ± 4.0 percentage points, p < 0.001; Fig. 5l), and a similar rise time from trigger onset to peak activity in the two conditions (p = 0.814; Extended Data Fig. 3b), indicating that once initiated, the neural transition evolved at a similar rate across conditions. Together, these findings indicate that cerebellar block primarily delayed recruitment of the otherwise largely preserved preparation-to-movement trigger, providing a population-level neural correlate of the prolonged reaction times.

### Cerebellar predictions are integrated into cortical activity in a spatiotemporally selective manner

To verify the functional importance of the cerebellar predictions we tested their specificity, both in terms of the cortical area which integrates these signals and the time windows in which these predictions are integrated. First, we found that the effect of cerebellar block on preparatory-to-early-movement predictive performance was significantly smaller in primary somatosensory cortex than in motor cortex (p = 0.008; Extended Data Fig. 4a), indicating regional specificity. Second, the prediction of late-movement activity (when feedback was already available) from preparatory activity showed no significant change during cerebellar block (p = 0.240; Extended Data Fig. 4b), although in both conditions the prediction was weaker than the prediction of early-movement states (across all sessions: early vs. late in control = 0.14 ± 0.01 vs. 0.08 ± 0.01, p < 0.001; early vs. late in block = 0.09 ± 0.01 vs. 0.08 ± 0.01, p = 0.074), indicating that the block-induced deficit was specific to the early phase of movement (condition × epoch interaction: F(1, 150.0) = 15.05, p < 0.001). Finally, we asked whether the impaired kinematic predictions were specific to the preparatory period. To this end, we repeated the neural-to-behavior regression analyses but instead of using preparatory neural activity we used movement-period neural activity preceding the peak hand speed. In this case, no significant effect of cerebellar block was detected on the prediction of either hand position (p = 0.831; Extended Data Fig. 4c) or peak hand speed (p = 0.544; Extended Data Fig. 4d), indicating that the movement-period activity retained its relationship with the resulting kinematics.

Together, these controls indicate that cerebellar block selectively weakened the predictive relationship between preparatory activity and early-movement neural states and initial kinematics, rather than causing a general loss of neural or kinematic predictability.

Importantly, movement-period cortical activity retained comparable predictive power for the measured reach kinematics.

### Computational modeling suggests cerebellar signals are essential for both setting and stabilizing the cortical preparatory states

What properties of cerebellar signals are required to establish appropriately configured preparatory states and maintain their predictive link to subsequent movement-related activity? To address this question, we first considered a previously published model of a recurrent motor-cortical network controlling a two-link arm. In this model thalamocortical inputs that act specifically during motor preparation drive a rapid convergence to target-specific preparatory states by countering deviations likely to disrupt the future movement (Kao, Sadabadi et al. 2021). However, in this model, progressively weakening the thalamocortical input alone failed to reproduce the observed changes in preparatory population structure: effective dimensionality (as quantified by the participation ratio) decreased rather than increased (Fig. 6a), and subspace misalignment remained smaller than expected from random subspaces derived from the control covariance structure (Fig. 6b). These findings suggest that the corrective thalamocortical input implemented in the original model is insufficient to explain the effects of cerebellar block on preparatory population structure.

**Fig. 6.**
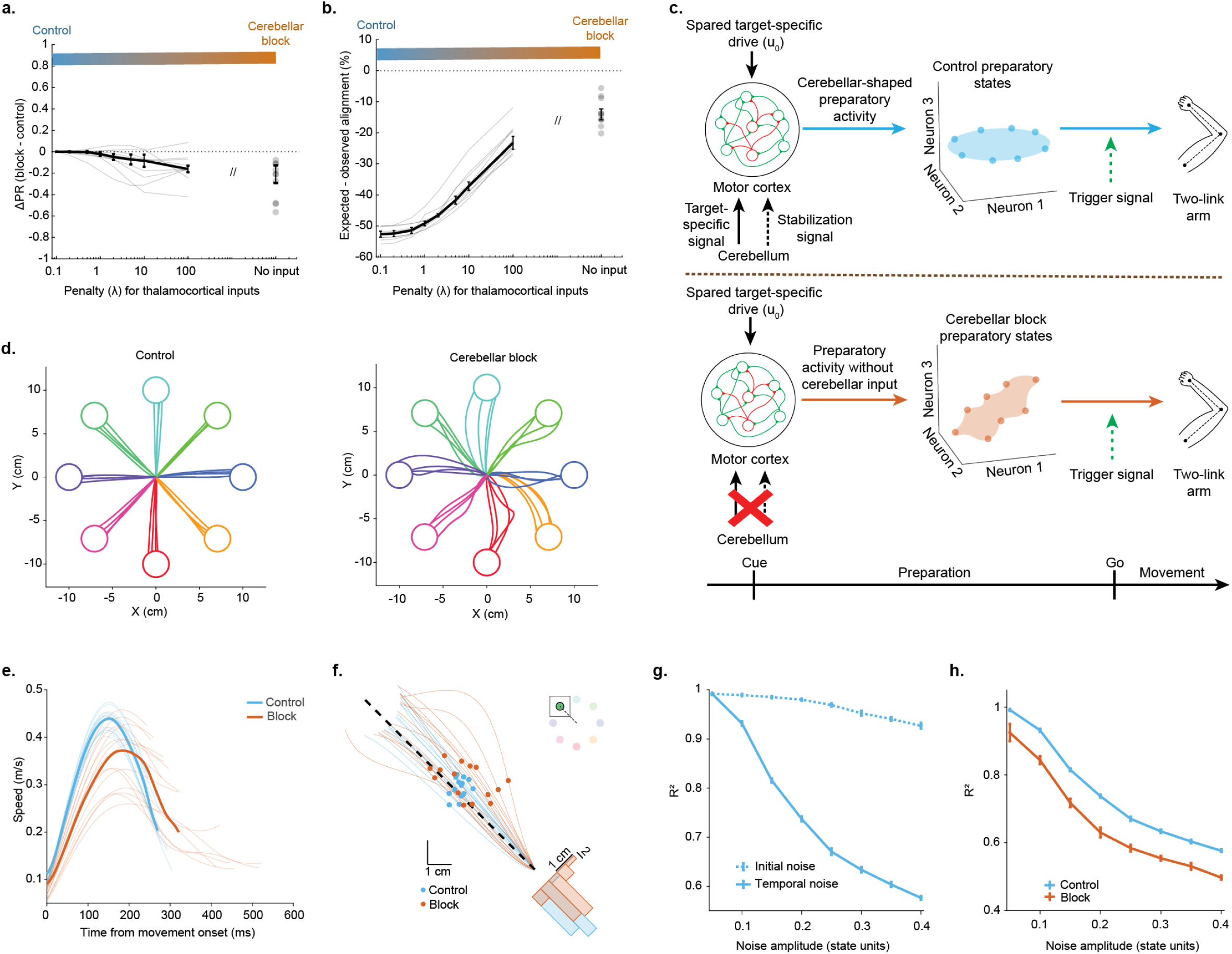
Computational model for potential mechanisms of cerebellar contributions to preparatory activity in the motor cortex. **a,** Effect of progressively weakening thalamocortical input as formulated by Kao et al. (Kao, Sadabadi et al. 2021) on motor cortical preparatory dimensionality. The penalty *λ* (x-axis) for the input was increased from 0.1 to 100 (which simulates progressively weaker inputs); an additional condition was included in which the input was set to zero thereby simulating cerebellar block (i.e., *λ* = ∞). Y-axis values indicate the change in participation ratio (ΔPR) relative to the *λ* = 0.1 reference (i.e., the simulated ‘control’ condition). Thin grey lines show individual networks and the thick black line and error bars show the median ± s.e. across the simulated cortical networks (*n* = 10). **b,** Alignment deficit (expected − observed alignment) across the same *λ* sweep as in **a**. Negative values indicate smaller misalignment than expected (calculated from the control covariance-matched random-subspace null). Conventions are as in **a**. During the simulated ‘cerebellar block’, both change in PR and alignment deficit remained opposite in sign to those observed experimentally (change in participation ratio relative to simulated ‘control’ = −0.2 ± 0.1, p = 0.008; alignment deficit (expected − observed) = −14.1 ± 1.7 percentage points, p < 0.001). **c,** Schematic of the proposed expanded model. The spared target-specific drive (u₀), retained in both conditions, establishes the native preparatory states of the extended model when acting alone. During control (upper row), cerebello-thalamocortical input redirects preparatory activity toward movement-appropriate states (solid arrow) in addition to stabilizing these states (dashed arrow), the latter as proposed by Kao et al. (Kao, Sadabadi et al. 2021). During cerebellar block (lower row), these cerebellar signals are lost, resulting in a higher-dimensional preparatory structure with altered orientation. At the go signal, preparatory inputs are withdrawn and a target-independent transient movement drive (green arrow), which rises and subsequently decays during movement execution, is applied. This drive serves as a functional analogue of the trigger signal characterized in Fig. 5 and remains identical across both conditions, as does the downstream motor system. **d,** Simulated hand trajectories to the eight targets (4 trials per target) during control and cerebellar block conditions at a pre-specified noise level using network 8. Traces were terminated when the hand first entered the peripheral target boundaries. **e,** Representative hand-speed profiles for 15 successful trials to target 6 from the same network. Thin lines show individual trials and thick lines show condition medians. Traces were terminated when the hand first entered the peripheral target boundaries. Median traces were Gaussian-smoothed with a 50-ms window for visualization only. **f,** Hand trajectories for the same trials as in **e**; filled circles indicate hand position at peak speed, and the lower right inset shows the distribution of Euclidean distances from the condition median across all 30 successful trials per condition. Histogram bar heights are proportional to the number of trials in each distance bin. For **d–f**, displayed trajectories were sampled only from successful trials, defined as reaches entering the peripheral target boundary within 600 ms of the go signal. **g,** Cross-validated R² for prediction of early-movement activity from preparatory activity in the model during the simulated control condition as initial-state noise (dashed) or ongoing temporal noise (solid) was independently increased, while the other noise source was held constant. **h,** Cross-validated R² during simulated control and cerebellar block across the same temporal-noise levels as in **g**, with initial-state noise held constant. In **g** and **h**, points and error bars indicate median ± s.e. across the simulated cortical networks (*n* = 10). Each network contained eight reach targets with 30 trials per target and condition. Noise-floor R² values were −0.01107 ± 0.00009 for the control initial-state-noise sweep and −0.010470 ± 0.000022 for the control temporal-noise sweep (**g**), and −0.010468 ± 0.000015 for the cerebellar-block temporal-noise sweep (**h**). Values represent the mean ± s.e.m. across the ten networks of the network-specific median R² across the eight tested noise amplitudes.

We therefore extended the model by introducing a state-setting component into the cerebello-thalamocortical input alongside its corrective component. The state-setting signals organized preparatory activity within a movement-appropriate, low-dimensional subspace.

The removal of the cerebellar-dependent components exposed the higher-dimensional preparatory structure with altered orientation that was established by a spared target-specific drive (Fig. 6c). We calibrated this native structure using the experimentally observed changes in dimensionality and alignment (Extended Data Fig. 5a–c). Unlike in our experimental data, where failures could also arise from factors such as fluctuations in attention or motivation, simulated movements evolved deterministically from the preparatory state achieved at the go signal. Therefore, quantitative analyses of the model included both successful and unsuccessful trials. Notably, although movement kinematics were not used for the model calibration, removing cerebellar-dependent input reduced peak hand speed by 29.6 ± 2.5% (p < 0.001) and increased hand-position dispersion at peak speed by 395.4 ± 63.0% (p = 0.031; Fig. 6d–f), resembling the slower, more variable hand trajectories observed experimentally under cerebellar block.

We next asked whether loss of cerebellar-dependent inputs in the extended model could weaken the preparatory-to-early-movement predictive link. To this end, we introduced two sources of high-dimensional noise during preparation: initial-state noise, representing trial-to-trial fluctuations in the cortical state at cue onset, and temporal noise, representing ongoing stochastic fluctuations in time (analogous to thermal noise). Predictive performance was quantified using the same regression framework applied to the neural data (i.e., linear regression of top PCs). With cerebellar signals intact, increasing initial-state noise from 0.05 to 0.40 (see Methods) produced only a modest reduction in predictive R² (0.992 ± 0.001 to 0.927 ± 0.006; Friedman test: χ²(7) = 67.63, p < 0.001), whereas increasing temporal noise across the same range produced a substantially larger reduction (0.992 ± 0.001 to 0.576 ± 0.004; χ²(7) = 70.00, p < 0.001; Fig. 6g). We therefore examined how cerebellar block affected prediction across temporal-noise levels. At every tested level, predictive R² was further reduced under cerebellar block relative to control (all eight p < 0.001; Fig. 6h; block – control R² = –0.087 ± 0.008 over the eight noise levels). Thus, cerebellar-dependent inputs help maintain the preparatory-to-movement predictive relationship in the presence of ongoing neural noise during preparation.

Therefore, our model suggests two distinct contributions of cerebellar signals to motor preparation: sustained target-specific signals help establish appropriately organized, low-dimensional preparatory states, while fast corrective signals enable rapid convergence to these states. Their combined loss thus provides a potential mechanistic explanation for both the altered preparatory population structure and its weakened predictive link to subsequent movement-related activity in the presence of neural noise.

## Discussion

The feedforward control of ballistic movements must rely on predictions of motor outcomes to overcome delays in sensory feedback (Wolpert and Ghahramani 2000, Shadmehr, Smith et al. 2010). Although the cerebellum has long been implicated in generating such predictions (Wolpert, Miall et al. 1998, Sokolov, Miall et al. 2017, Tsay and Ivry 2026), how and when these signals are incorporated into motor-cortical activity remains unclear. Here, we addressed this question by reversibly disrupting cerebellar outflow. We found that (1) cerebellar block markedly misconfigured preparatory population activity by increasing its dimensionality and altering its subspace orientation relative to control, (2) these misconfigured preparatory states became substantially less predictive of subsequent early-movement activity and initial motor output, and (3) compensation by the remaining motor circuitry was limited and accompanied by a strategic shift in motor behavior. Notably, despite the pronounced alterations in cortical preparatory activity, the population structure of the preparation-to-movement trigger signal remained largely preserved, and movement-period activity remained similarly predictive of reach kinematics. These findings provide causal evidence that cerebellar signals constrain and shape cortical preparatory states, thereby linking motor planning to subsequent motor output and providing the foundations for predictive motor control.

### Cerebellar predictive signals shape cortical preparatory states to establish their link to movement-related activity

Motor preparation has largely been characterized in terms of population dynamics within the motor cortex (Churchland, Cunningham et al. 2010, Shenoy, Sahani et al. 2013, Churchland and Shenoy 2024). However, increasing evidence from both experimental (Guo, Inagaki et al. 2017, Gao, Davis et al. 2018, Chabrol, Blot et al. 2019, Nashef, Mitelman et al. 2021) and theoretical (Kao, Sadabadi et al. 2021) studies suggests that subcortical inputs may sustain or modulate cortical preparatory activity. Our results provide a causal extension of this idea: cerebellar signals are not merely permissive but actively configure cortical preparatory states for the forthcoming movement. When cerebellar output was disrupted, motor-cortical preparatory activity was broadly misconfigured, as evident in its increased dimensionality, the altered orientation of its subspace and changes in the covariance structure of trial-to-trial activity. Given that preparatory states are thought to provide the initial conditions for movement-related dynamics (Churchland, Cunningham et al. 2010, Shenoy, Kaufman et al. 2011, Shenoy, Sahani et al. 2013, Churchland and Cunningham 2014), this misconfiguration likely accounts for the impaired initial motor output observed here and, at least in part, for the motor deficits reported in cerebellar ataxia (Bastian, Martin et al. 1996, Oh, Cao et al. 2025). Importantly, preparatory activity during cerebellar block became less predictive of subsequent early-movement activity. This may seem counterintuitive as higher-dimensional activity could accommodate a wider range of signals. A possible explanation is that, during cerebellar block, preparatory activity becomes distributed across dimensions that have little bearing on the forthcoming movement, akin to the *prospectively null* dimensions proposed by Kao et al. (Kao, Sadabadi et al. 2021). Cerebellar signals may thus organize preparatory activity into a compact population representation containing a larger and more predictive set of movement-relevant dimensions, akin to the *prospectively potent* dimensions proposed by Kao et al.

Our results suggest that the role played by cerebellar signals in predictive motor control is not only important but also largely indispensable. This is evident from the limited capacity of the remaining motor circuitry to compensate for their loss. Specifically, when the monkeys performed repeated trials under cerebellar block, there was a rapid but incomplete improvement in preparatory-to-movement predictability and in the convergence of preparatory dynamics across the first few trials. Given that prediction models and reference states were estimated predominantly from later trials, this improvement may reflect stabilization of preparatory dynamics under cerebellar block rather than restoration of the original preparatory organization. The time frame of this early recovery resembles the fast phase of motor learning, during which behavioral improvement can occur within very few trials, potentially involving reorganization of cortical population activity (Karni, Meyer et al. 1998, Muellbacher, Ziemann et al. 2002) while preserving downstream output mappings (Perich, Gallego et al. 2018) through changes in inputs or local connectivity (Feulner, Perich et al. 2022). It is therefore possible that the early compensation we observed reflects similar cortical mechanisms, though further work will be needed to verify this possibility. The incompleteness of the recovery is particularly noteworthy given that spared neural circuits can often compensate for focal inactivation (Fetsch, Odean et al. 2018, Jeurissen, Shushruth et al. 2022). Additionally, it appears that in our study, the monkeys used slower movements as a behavioral strategy to mitigate the inability to fully compensate for the loss of cerebellar signals (Sinha, Israely et al. 2025).

### Cerebellar contributions are particularly important during motor preparation

Our data showed a substantial impact of cerebellar block on pre-movement preparatory states. One possibility was that these changes were a part of a more general, nonspecific disruption of motor-cortical activity that similarly affected all stages from planning to execution. However, our results argue against this possibility. First, the population dimension associated with the preparation-to-movement transition (i.e., movement-direction-invariant trigger dimension) was largely preserved during cerebellar block. Although previous studies have implicated cerebellar signals in movement initiation (Tsutsumi, Chadney et al. 2020, Dacre, Colligan et al. 2021), our findings suggest that the population structure of the trigger signal does not critically depend on cerebellar output, at least in our delayed-reaching task. This is consistent with evidence that movement-triggering signals can arise through non-cerebellar pathways (Inagaki, Chen et al. 2022). Second, cerebellar block markedly weakened the preparatory prediction of early-movement activity but not that of late-movement activity, when sensory feedback and online correction become increasingly important (Omrani, Murnaghan et al. 2016, Suway and Schwartz 2019). This pattern is consistent with the relative preservation of feedback control in individuals with cerebellar ataxia (Zimmet, Cao et al. 2020, Parrell, Kim et al. 2021). Finally, movement-period cortical activity remained similarly predictive of trial-to-trial variation in reach kinematics despite the impaired motor output, consistent with the notion that abnormal motor commands arise, at least in part, from misconfigured preparatory states. Taken together, these results suggest that, in our task, cerebellar output was particularly important for establishing the appropriate preparatory states.

Our emphasis on motor preparation does not imply that cerebellar output is dispensable during movement execution. Cerebellar output provides a strong excitatory drive to motor cortical neurons before and during movement (Hore and Flament 1988, Nashef, Cohen et al. 2018, Nashef, Cohen et al. 2019). Such a drive may not be directly related to the detailed motor plan but may facilitate the generation of motor output. Indeed, studies manipulating cerebellar nuclear activity (Becker and Person 2019) or silencing motor thalamic activity (Sauerbrei, Guo et al. 2020) have demonstrated the importance of subcortical inputs during movement execution. It is possible, therefore, that our instructed-delay reaching paradigm revealed a particularly prominent cerebellar contribution to cortical preparatory activity because of its strong reliance on feedforward control.

### A computational model provides a data-driven dynamical systems framework of cerebellar control of motor preparation

We used a computational model to investigate the properties of cerebellar signals required to organize motor-cortical preparation. As a starting point, we used a previously published recurrent-network model of the motor cortex in which thalamocortical inputs (gated to operate specifically during the preparatory period) were shown to facilitate rapid convergence toward movement-appropriate preparatory states by correcting deviations that could disrupt subsequent movements (Kao, Sadabadi et al. 2021). However, our simulations showed that removing this corrective input alone could not explain the misconfiguration of the preparatory structure observed during cerebellar block. Reproducing the experimentally observed changes in preparatory organization required cerebellar signals to also provide sustained, target-specific state-setting inputs that constrained preparatory activity in the motor cortex to a task-specific, low-dimensional, optimally oriented subspace under control conditions. This suggests that cerebellar signals not only stabilize cortical preparatory states but also correctly configure them for the intended movement. The cerebellum may use its internal models of limb dynamics to shape the target-specific preparatory states established by inputs potentially originating from upstream cortical planning networks (Schweighofer, Arbib et al. 1998). In our previous work, we used a simpler model showing that task-structured cerebellar input could constrain preparatory dimensionality to facilitate generalization of learned motor adjustments during force field adaptation (Israely, Ninou et al. 2025). Our present findings extend this proposal by linking task-specific preparatory organization to the generation of appropriate motor output. They are consistent with modeling studies showing that learned cerebellar predictions can shape task-specific cortical dynamics despite fixed recurrent connectivity (Pemberton, Chadderton et al. 2024), and that inputs from upstream brain regions can organize preparatory activity, whereas movement-related dynamics arise predominantly from recurrent connectivity within the motor cortex (Bachschmid-Romano, Hatsopoulos et al. 2023).

Although our model was calibrated to reproduce the experimentally observed changes in preparatory population structure, it also generated the weakening of the preparatory-to-movement predictive link during cerebellar block. Specifically, removing both the state-setting and corrective-control components weakened preparatory-to-movement prediction across the tested levels of temporal noise, suggesting that these inputs collectively help maintain a reliable preparatory-to-movement relationship despite ongoing neural fluctuations.

Our model provides a functional abstraction of cerebellar contributions to cortical preparation without explicitly modeling the cerebellar circuitry or the computations generating these inputs. The proposed decomposition distinguishes two functional contributions of cerebellar input rather than prescribing a unique computational implementation. An important assumption of our model is that cerebellar corrective mechanisms have access to information about both the current cortical state and the desired preparatory state. Cortico-ponto-cerebellar projections could convey information about ongoing cortical activity and the intended movement (Kelly and Strick 2003, Zhu, Hasanbegović et al. 2023), whereas learned internal models within the cerebellum could help specify the desired preparatory state (Wolpert, Miall et al. 1998, Li and Mrsic-Flogel 2020). Recent evidence that cerebellar granule-cell representations preserve the low-dimensional geometry of cortical activity while reorienting across behavioral contexts suggests a potential computational basis for generating the task-specific cerebellar signals proposed here (Garcia-Garcia, Wójcik et al. 2026). How these computations within the cerebellum translate into signals that shape cortical preparatory dynamics remains to be established.

In summary, our findings suggest that cerebellar predictive computations act not only as signals that refine an emerging motor command, but as inputs that help correctly configure the cortical states from which that command is generated. The outcome of this process is a compact preparatory representation that is predictive of subsequent movement-related activity, despite occupying a subspace that is largely orthogonal to it. Importantly, these signals are indispensable, and, in their absence, compensation is limited and is associated with a strategic shift in motor behavior. Having established a causal contribution of cerebellar output to cortical preparatory processes, a key next step is to resolve when and how this influence is exerted. Temporally restricted perturbations during preparation, the preparation-to-movement transition, and movement execution could help distinguish the causal roles of cerebellar signals across these stages, while simultaneous recordings across the cerebellum, motor thalamus, and motor cortex could reveal how population dynamics are transformed along this pathway. Closed-loop perturbations triggered by specific cortical population states could further test whether cerebellar input actively steers preparation toward movement-appropriate configurations. Together, such approaches could reveal the circuit mechanisms through which cerebellar predictive signals shape cortical dynamics to support predictive motor control.

## Methods

### Experimental subjects

This study was conducted in two institution-owned adult female cynomolgus monkeys (Macaca fascicularis; 5–8 kg) procured by the Hebrew University of Jerusalem from the B Virus Free Cynomolgus Monkey Breeding Farm (Mazor Farm), Mazor, Israel. All experimental protocols, including animal care, surgical procedures, behavioral paradigms and neural recording procedures, were approved and supervised by the Institutional Animal Care and Use Committee of the Hebrew University of Jerusalem (approval no. MD-19-15835-4) and were in accordance with the Hebrew University Guidelines for the Use and Care of Laboratory Animals in Research.

### Behavioral task

The monkeys performed an instructed-delay center-out reaching task while seated in a primate chair facing a vertical touchscreen positioned approximately 25 cm in front of them. Reaches were performed with the right arm and were otherwise unconstrained. Each trial began when the monkey acquired and maintained contact with a central target on the touchscreen. After a 450–550 ms center-hold period, one of eight peripheral targets (evenly distributed around the central target at a radial distance of 10 cm) appeared while the central target remained visible. The peripheral target specified the location of the upcoming reach. Monkeys were required to maintain the central hold throughout a variable delay period (monkey N: 500–650 ms; monkey T: 500–800 ms). Disappearance of the central target served as the go signal and instructed the monkey to reach to the cued peripheral target. The monkey was given 1 s following the go signal to acquire the peripheral target and was required to maintain contact with it for 50 ms. Successful trials were rewarded with a drop of applesauce.

### Surgical procedures

After training, the monkeys were implanted under general anesthesia with a square recording chamber (21 × 21 mm) stereotactically positioned over the contralateral upper-limb region of the motor cortex. During the same procedure, a round chamber (19 mm diameter) was implanted over the estimated entry point to provide access to the ipsilateral superior cerebellar peduncle (SCP). A postoperative MRI was subsequently used to plan the trajectory for insertion of the chronic stimulating electrode. After recovery and retraining, a custom platinum–iridium tapered concentric bipolar electrode (PICEAX3-200; Microprobes for Life Science, Inc., Gaithersburg, MD, USA) was inserted through the round chamber along the planned trajectory. During insertion, stimulation-evoked multi-unit activity in the primary motor cortex was monitored to identify the location at which the stimulating electrode was secured (Nashef, Cohen et al. 2018, Nashef, Rapp et al. 2018).

All surgical procedures were performed under aseptic conditions and general anesthesia. Anesthesia was induced by intramuscular administration of ketamine hydrochloride (10 mg/kg) and medetomidine hydrochloride (Domitor; 0.1 mg/kg). Following endotracheal intubation, anesthesia was maintained with 1–3% isoflurane delivered in a nitrous oxide–oxygen mixture. Anesthetic depth and physiological status were continuously monitored using electrocardiography, heart rate, respiratory rate, peripheral oxygen saturation, end-tidal CO₂, noninvasive blood pressure, and rectal body temperature. Carprofen (Rimadyl; 4 mg/kg, s.c.) and ceftriaxone (35 mg/kg, i.m.) were administered perioperatively and postoperatively under veterinary supervision.

After all the experiments were completed, the implants were surgically removed and the surgical sites closed. Once they had recovered under veterinary supervision, both monkeys were relocated to the Ben-Shemen Primate Sanctuary (Israeli Primate Sanctuary Foundation).

### High-frequency stimulation of the superior cerebellar peduncle

Cerebellar signals to the motor cortex were reversibly disrupted using high-frequency stimulation (HFS) of the SCP, as described previously (Nashef, Cohen et al. 2019, Sinha, Israely et al. 2025). Stimulation consisted of biphasic rectangular pulses (200 μs per phase) delivered at 130 Hz with an intensity of 150–250 μA. This manipulation has previously been shown to reproduce impairments in movement timing and coordination characteristic of cerebellar ataxia and to disrupt movement-related activity in the motor cortex (Nashef, Cohen et al. 2019, Israely, Ninou et al. 2025, Sinha, Israely et al. 2025). We therefore refer to trials performed during HFS as *cerebellar block* trials. The physiological basis, validation, and limitations of this manipulation have been documented in detail in our previous publications (Nashef, Cohen et al. 2019, Sinha, Israely et al. 2025).

### Data collection protocol

Each monkey performed the experimental task for several days (sessions). A total of 99 and 85 sessions of data were collected from monkeys N and T, respectively. Each session contained alternating blocks of control trials (≈ 60 trials) and trials with the superior cerebellar peduncle blocked using HFS (≈ 60 trials) as described above, with a 5-min rest period between successive blocks of trials. For each set of cerebellar-block trials, HFS was initiated before the first trial and maintained continuously throughout the ≈60 trials. Throughout this study, we refer to control and cerebellar-block trials as the two experimental *conditions*.

### Behavioral data acquisition and preprocessing

We tracked right upper-limb movements at 120 Hz with two synchronized infrared cameras operated through Motive software (OptiTrack Inc.). A data acquisition system (Ripple Inc.) provided temporal alignment between the camera recordings and behavioral events generated in MATLAB using Psychtoolbox (Brainard 1997, Pelli 1997, Kleiner, Brainard et al. 2007). Three-dimensional positions of the shoulder, elbow, wrist, and base and tip of the middle finger were reconstructed offline using DeepLabCut (Mathis, Mamidanna et al. 2018), trained on manually annotated video frames.

The reconstructed trajectories were filtered using DeepLabCut’s default five-frame median filter and then low-pass filtered bidirectionally using a fourth-order Butterworth filter with a 15-Hz cutoff frequency (Takahashi, Best et al. 2017). The filtered trajectories were subsequently resampled from 120 to 1,000 Hz using piecewise cubic Hermite interpolation.

Hand position was defined as the midpoint between the reconstructed base and tip of the middle finger. Tangential hand velocity was calculated from the three-dimensional hand-position trajectory using three-point numerical differentiation. Tangential hand speed was then calculated as the Euclidean norm of the resulting three-dimensional velocity vector. Movement onset was estimated from the tangential hand-speed profile using a threshold of 20% of the trial-specific post-go peak speed (Khanna and Carmena 2017, Inoue, Mao et al. 2018).

### Neural data acquisition and preprocessing

Neural activity was recorded from different regions of the sensorimotor cortex using two types of electrodes: (i) up to four simultaneously inserted glass-coated tungsten microelectrodes (impedance, 400–600 kΩ at 1 kHz) attached to a computer-controlled microdrive (EPS, Alpha Omega, Israel), and (ii) up to two simultaneously inserted multichannel linear probes, consisting of either 32-channel S-Probes (Plexon Inc., Dallas, TX, USA) with inter-channel separation of 150 µm or 128-channel Deep Array probes (Diagnostic Biochips, Inc., Glen Burnie, MD, USA) with inter-channel separation of 40 µm, attached to a computer-controlled microdrive (Thomas RECORDING GmbH). Probes were lowered to cover the maximum depth of the cortex while ensuring at least 1–2 electrodes of the 32-channel probes (7–8 electrodes of the 128-channel probes) were above the cortical surface based on measurements of the dural thickness from the post-surgical MRI and the absence of cortical local field potentials and spiking activity in the channels. Neural signals were acquired using a Grapevine neural interface processor (Ripple Neuro, Salt Lake City, UT, USA), filtered from 0.3 Hz to 7.5 kHz, and digitized at 30 kHz with 16-bit resolution (0.25 µV/bit) using the Trellis Software Suite. Signals were then band-pass filtered bidirectionally from 300 to 6,000 Hz using a fourth-order Butterworth filter to isolate the spike-frequency band.

For offline spike extraction, stimulation artifacts produced by SCP stimulation were removed from the signal by subtracting the average stimulation-artifact waveform (Ruach, Mitelman et al. 2015, Nashef, Cohen et al. 2018). The artifact-corrected signals were then subjected to spike sorting. Recordings obtained with the glass-coated tungsten microelectrodes were manually spike sorted and curated using Offline Sorter (Plexon Inc.). Recordings obtained with the multichannel probes were spike sorted using Kilosort4 (Pachitariu, Sridhar et al. 2024) and manually curated using Phy (Rossant, Kadir et al. 2016) by reviewing the consistency of the multichannel waveform, refractory-period violations, and stability of template amplitude throughout the session (Trautmann, Stavisky et al. 2019).

Since the activity of a single neuron can be detected across multiple neighboring contacts of a high-density probe, Kilosort4 jointly uses the spatiotemporal waveform across channels and automatically merges highly similar templates to reduce duplicate unit detection (Pachitariu, Sridhar et al. 2024). During manual curation, residual duplicate clusters were further identified based on similarity of their multichannel waveform profiles and overlap in spike times, and clusters judged to represent the same unit were merged (Trautmann, Stavisky et al. 2019, Dixon, Merrick et al. 2021). Unit activity was further inspected to identify and remove trials with recording-related drift or progressive loss of unit activity across consecutive control and cerebellar-block trial-blocks (Dickey, Suminski et al. 2009). Spike-isolation quality was quantified using the previously described isolation score (Joshua, Elias et al. 2007). Median isolation scores were 0.696 ± 0.014 in monkey N and 0.624 ± 0.010 in monkey T, with 66.3% and 59.2% of the units having scores greater than 0.5, respectively. Since the analyses focused on population-level activity across the motor cortex rather than area-specific differences, neurons recorded from the premotor and primary motor cortices were pooled.

### Identification of cortical areas and somatotopic motor representations

At each recording site, the somatotopic motor representation was characterized using intracortical microstimulation (ICMS). Trains of stimuli were delivered at 333 Hz for 50 ms at intensities up to 60 μA, and the body part showing an observable evoked movement was recorded as the motor representation of the site (Nashef, Cohen et al. 2019). Cortical areas were classified using the combination of the ICMS movement threshold and the anterior–posterior location of the penetration relative to the central sulcus. Sites with low movement thresholds (≤15 μA) located up to 5 mm anterior to the central sulcus were classified as primary motor cortex (M1). Sites located >5 mm anterior to the central sulcus (often with movement thresholds ≥25 μA or no detectable response at the maximum tested intensity) were classified as premotor cortex. Premotor sites were further designated as dorsal or ventral premotor cortex according to their mediolateral location relative to the spur of the arcuate sulcus. Sites located caudal to the central sulcus that required higher stimulation intensities or showed no detectable motor response were classified as somatosensory cortex.

### Trial-count balancing for session-level estimates

Unless otherwise specified, analyses of experimental data were restricted to successful trials, except when calculating task success rates. For several analyses described below, a single estimate was derived for each session and condition and used as the statistical unit. To prevent differences in trial number or target distribution from biasing these session-level estimates, control and cerebellar-block trials were balanced separately within each target. For each target, an equal number of trials was randomly sampled without replacement from the two conditions. The analysis-specific measure was then computed from the balanced trial samples and combined across targets as appropriate. This procedure was repeated 1,000 times, and the median across resamples was retained as the session-level estimate for each condition. Unless otherwise stated, these session-level estimates served as the statistical units. Analysis-specific session inclusion criteria are summarized in Table 1. The target-averaged population-structure analyses used a separate, fixed-count sampling procedure described below.

**Table 1.**
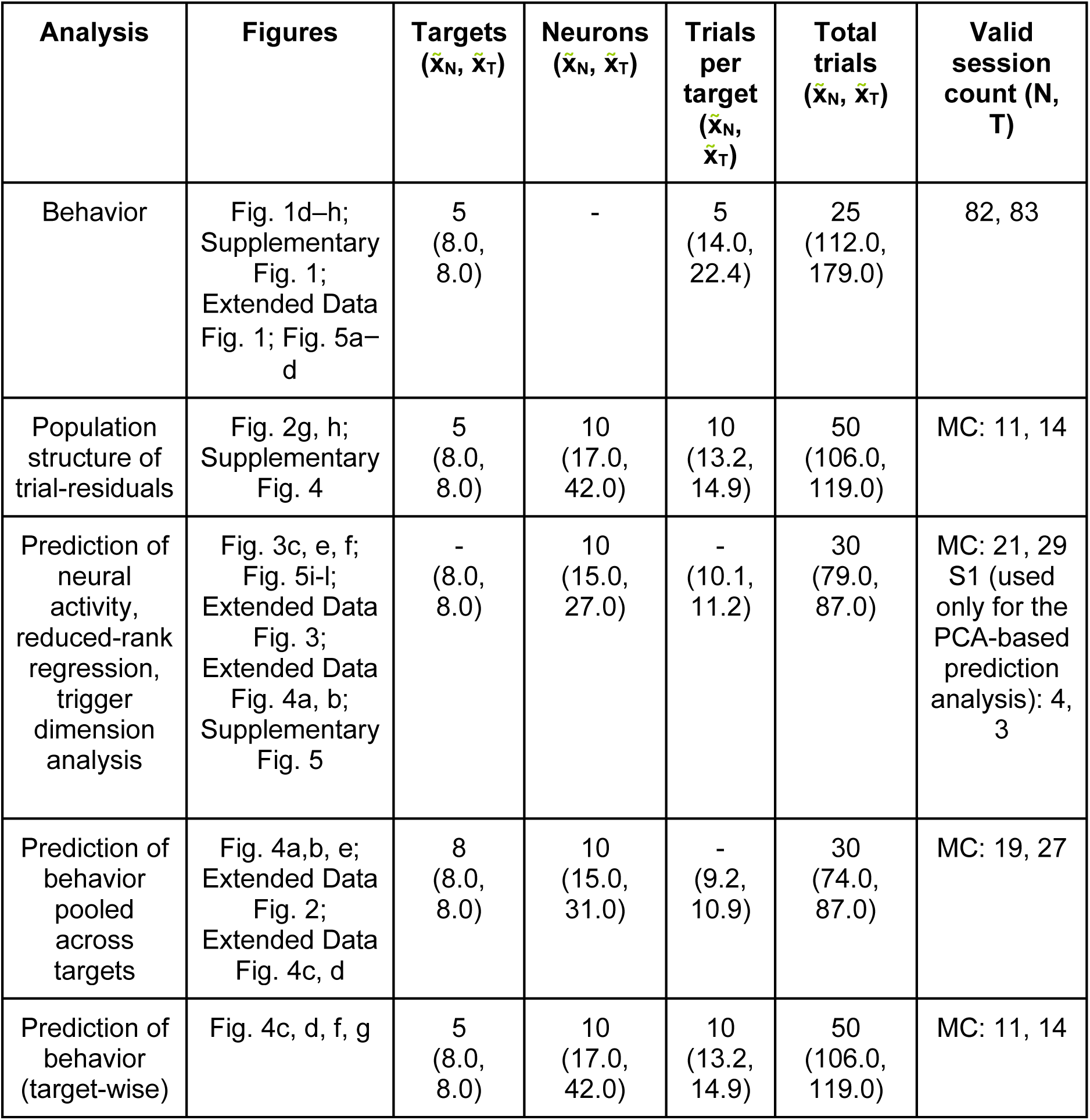
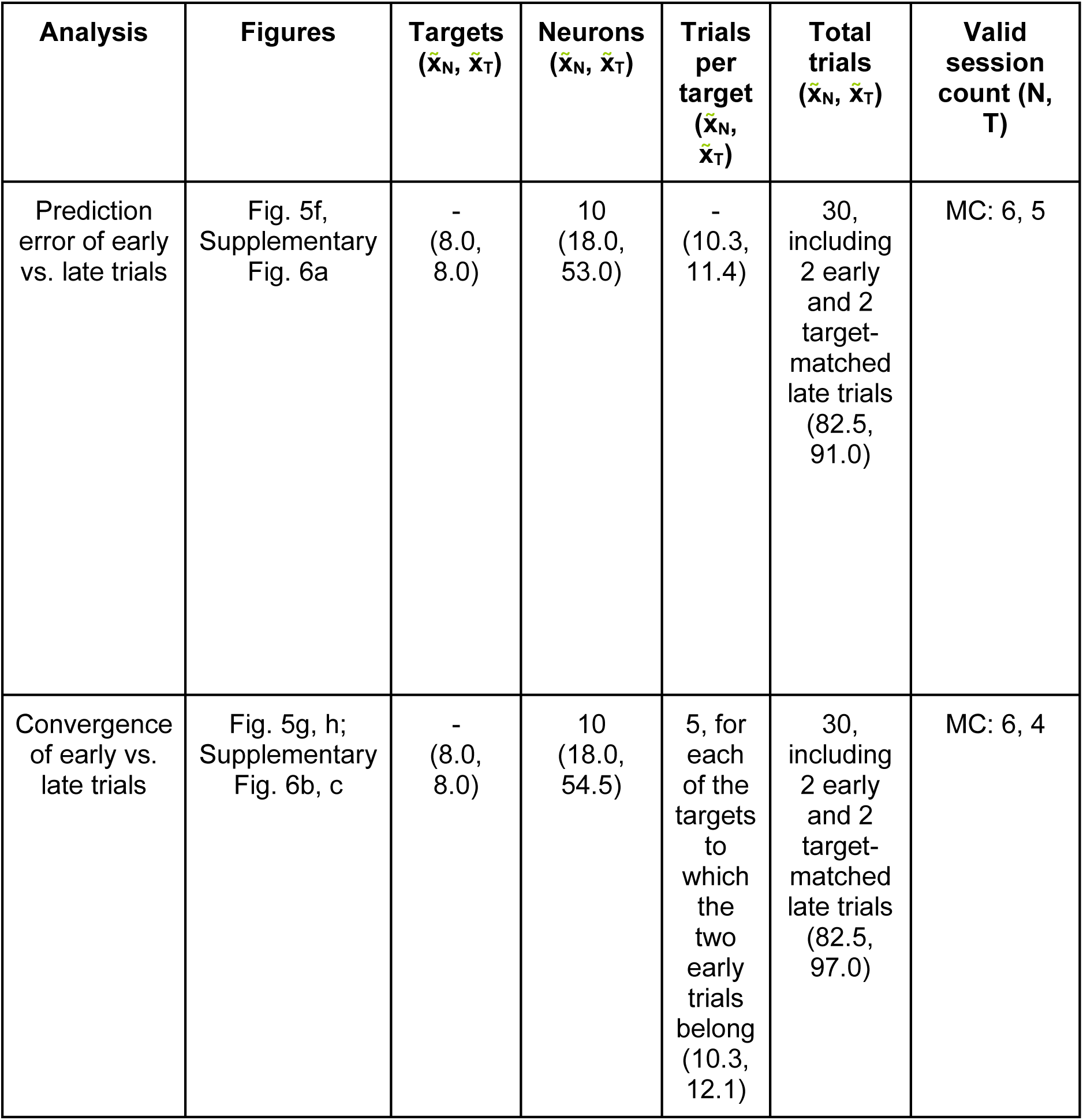
Session inclusion criteria for each analysis. Columns 3–6 report the minimum thresholds for inclusion of a session for each analysis. Values in parentheses indicate the corresponding median values across the included sessions for monkeys N and T, respectively. For neuron and target counts, values reflect those common to both the control and cerebellar-block conditions. For trial counts, the smaller of the control and cerebellar-block trial counts was determined separately for each target; these values were then averaged across available targets for the trials-per-target measure and summed across available targets for the total-trials measure. MC, motor cortex; S1, primary somatosensory cortex.

### Analyses of behavioral data

All analyses were performed in MATLAB (The MathWorks, Inc.). The primary behavioral measures were success rate, reaction time, peak hand speed, the coefficient of variation (CV) of peak hand speed, and the dispersion of hand position at peak hand speed. Success rate was defined as the proportion of successful trials within each target followed by averaging across targets. Reaction time was defined as the interval between the go signal and movement onset. Behavioral comparisons used the trial-balancing and session-level estimation procedure described above. Within each balanced resample, reaction time and peak hand speed were averaged separately for each target, whereas peak-speed coefficient of variation (CV) was calculated as the standard deviation divided by the mean peak speed. Target-specific values were then averaged across targets to obtain the corresponding session-level measure. Session inclusion criteria are provided in Table 1.

Hand-position dispersion was quantified separately for each target as the mean Euclidean distance of the single-trial hand positions at peak speed from their condition-specific median position. As movement speed can influence trajectory variability (Darling and Cooke 1987, Gutman, Latash et al. 1993), control and cerebellar-block trials were first matched one-to-one within each target for peak hand speed, retaining pairs whose peak speeds differed by no more than 5%. Dispersion was then calculated from the speed-matched trials and averaged across targets to obtain a session-level estimate. Cerebellar block also increased dispersion when this speed matching was omitted (data not shown), consistent with our previous findings (Sinha, Israely et al. 2025).

Cerebellar-block effects were calculated within each session as the block-minus-control difference and, where appropriate, as the percentage change relative to control:

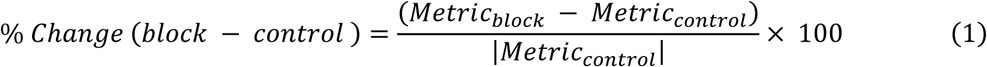

where *Metric_block_* and *Metric_control_* denote the corresponding session-level measure under cerebellar block and control, respectively. Monkey-specific summaries are reported as the median across sessions ± the bootstrap standard error of the median, estimated from 10,000 resamples of sessions with replacement. For success rate, effects were expressed as absolute percentage-point differences. Statistical comparisons were performed at the session level as described below (Statistical analysis).

To determine whether the effect of cerebellar block on reaction time (RT) depended on preparation time, reaction times were analyzed at the single-trial level using the following linear mixed-effects model:

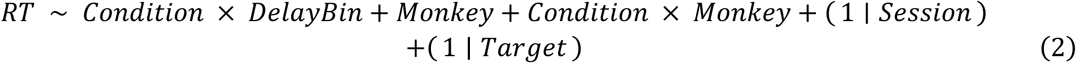

Although delay duration was selected from a continuous interval, its realized values were quantized by the 60-Hz display refresh rate (∼16.7-ms intervals). Delay was therefore treated as a categorical factor, avoiding an assumption of a linear relationship between delay duration and reaction time. For visualization (Extended Data Fig. 1), analogous linear mixed-effects models were fitted separately for each monkey, with condition, delay bin and their interaction as fixed effects and random intercepts for session and target.

### Selection of stable simultaneously recorded neural populations

Several analyses described below required simultaneously recorded neural populations. Since trials were retained separately for each neuron according to their firing-rate stability across successive blocks of trials (as explained above in the neural data preprocessing), the set of available trials differed across neurons within a session even though there was a considerable overlap of the stable trials across neurons. To retain a large common set of neurons and stable trials within each session and condition, we used a greedy intersection sweep approach. Trials were first ranked in descending order by the number of available neurons, retaining their original order in the case of ties, and added sequentially only if their inclusion preserved at least (*n*) neurons common to all selected trials. This procedure was repeated while sweeping (*n*) from 1 to the maximum number of available neurons, stopping if no trials were retained. Trial support was defined as the number of retained trials at each value of (*n*). We selected the operating point immediately before the first reduction in trial support exceeding 20% of its global maximum after that maximum was reached. If no such reduction occurred, the last operating point with nonzero trial support was selected. After this condition-specific selection, we further restricted the data to the neuronal population shared between the control and cerebellar-block conditions, ensuring that subsequent comparisons were performed using the same neurons. Consequently, the number of usable neurons, trials, targets and trials per target varied across sessions. Each analysis therefore included only sessions satisfying its specific data requirements; these inclusion criteria and the resulting session counts are summarized in Table 1 and referenced in the corresponding sections below.

### Single-trial firing-rate estimation

Several analyses described below required continuous estimates of firing rate on individual trials. Spike trains were aligned to the behavioral event relevant to each analysis and convolved at 1-ms resolution with a Gaussian kernel (s.d. = 30 ms) (Afshar, Santhanam et al. 2011). To prevent activity from an adjacent task phase from influencing estimates within epochs intended to isolate a specific phase, smoothing was performed using activity surrounding the analysis window except at predefined protected boundaries (analysis epochs are defined below). At these boundaries, the portion of the Gaussian kernel extending across the boundary was discarded and the remaining kernel was renormalized to unit area. Specifically, truncation was applied at cue onset for pre-cue activity, at the go signal for pre-go activity, at movement onset for early-movement activity, at 50 ms after peripheral-target touch for movement-end activity, and at −50 ms relative to peak hand speed for the pre-peak movement-period window. Windows intended to span an event (for example, the peri-movement onset window used for analyses of the trigger dimension) were smoothed without boundary truncation. Unless otherwise specified, these firing-rate estimates were used for the neural analyses described below.

As a robustness check, we repeated the following analyses (described below): (i) control-versus-cerebellar-block comparison of preparatory firing rates, (ii) the preparatory-to-early-movement neural prediction analysis, and (iii) the prediction of initial kinematics from preparatory activity using spike counts within the corresponding analysis epochs rather than temporally smoothed firing-rate estimates. The conclusions were unchanged (data not shown).

### Analysis of preparatory firing rates

To examine the preparatory modulation of neural activity, single-trial firing rates from stable trials were aligned to the go signal. To balance trial-counts across conditions and targets for each neuron, we repeatedly sampled an equal number of trials per target from the control and cerebellar-block conditions and averaged the resulting firing-rate estimates across 1,000 resamples. The mean firing rate of each neuron was then baseline-corrected using the mean activity during the 200 ms preceding cue onset and normalized by the standard deviation of the control-condition activity during the same baseline period.

For the primary analysis (Fig. 2a and b), we only included directionally tuned neurons (p < 0.05) and analyzed trials of each neuron’s preferred target and the two adjacent targets. Directional tuning was assessed using a resampling procedure (5,000 iterations) over the −500 to 500 ms interval around movement onset (Crammond and Kalaska 1996, Shalit, Zinger et al. 2012). Directional tuning and preferred targets were defined using trials from both conditions because cerebellar block preserves directional tuning (Nashef, Cohen et al. 2019). Neurons were required to have at least five trials per target for the tested targets in each condition for stable estimates of mean firing rates. For statistical comparisons, preparatory activity was quantified over the 500 ms preceding the go signal, with each neuron contributing one value per condition and serving as the statistical unit. Paired block − control comparisons were performed using the same normality-based paired t-test/Wilcoxon procedure described under Statistical analysis. To test whether the effect of cerebellar block differed between cortical areas, neuron-wise block − control changes in preparatory firing rate were compared between motor cortex and S1 using a two-sided two-sample t-test when normally distributed (Anderson–Darling test) and a two-sided Wilcoxon rank-sum test otherwise. Neuron counts were *n* = 662 and 2,465 for M1 + PM, and *n* = 111 and 280 for S1, in monkeys N and T, respectively.

As a robustness check, we repeated the analysis using all available neurons irrespective of directional tuning and trials from all eight targets. Neurons were required to have at least three trials per target, and trial counts were balanced across conditions separately for each target using the same resampling procedure (Supplementary Fig. 2a and b). Neuron counts were *n* = 1,048 and 3,824 for M1 + PM, and *n* = 229 and 425 for S1, in monkeys N and T, respectively.

Since recordings did not exhibit stimulation-induced saturation or blanking, after stimulation artifacts were removed by template subtraction, neural activity remained observable during stimulation dead time. Nevertheless, we repeated the analysis after correcting the firing rates observed under cerebellar block for a possible loss of spikes during the 0.5-ms interval following each stimulation pulse, as previously described (Nashef, Cohen et al. 2019). This correction did not alter the results (data not shown).

### Analysis of neural population structure

We analyzed neural population activity for four epochs: pre-cue (−100 to 0 ms relative to cue onset), pre-go (−100 to 0 ms relative to the go signal), early movement (0 to 100 ms relative to movement onset), and movement end (−50 to 50 ms relative to peripheral-target touch).

For each epoch, target-averaged firing rates were estimated separately for the control and cerebellar-block conditions using the same firing-rate estimation procedure described above. For balancing trial-counts across conditions, in each of 1,000 resamples, five trials were randomly selected without replacement for each neuron, target and condition, and their firing-rate estimates were averaged to construct the target-averaged population responses. All neurons had more than ten eligible trials per target in both conditions as the following target-averaged analyses did not require a common set of simultaneously available trials across all neurons. Each resample was drawn afresh from the complete eligible trial pools. Thus, trial counts were fixed across neurons, targets and conditions, while trial composition varied in both conditions. Activity was sampled every 10 ms within each epoch. For each condition *c* and epoch *e*, target-averaged activity was arranged in a matrix *X_c_*^(*e*)^ ∈ ℝ^8*T_e_*×*N*^, where *T_e_* is the number of sampled time points in epoch *e*, *N* is the number of neurons, rows corresponded to target × time-point observations and columns to neurons. To prevent high-firing-rate neurons from disproportionately influencing the population analyses, firing rates were normalized separately for each neuron. For this purpose, we concatenated the neuron’s trial-averaged control activity from −500 to 0 ms relative to the go signal and −50 to 450 ms relative to movement onset for all targets and calculated its standard deviation across time. Values below 1 were set to 1 to avoid amplifying low-variance neurons (Ames, Ryu et al. 2019). The same normalization was applied to both conditions. To remove target-invariant population activity, responses were subsequently mean-centered separately within each condition by subtracting, at every time point, each neuron’s mean response across targets from its response to each individual target (Elsayed, Lara et al. 2016).

We characterized population structure using two measures. First, effective dimensionality was quantified using the participation ratio (PR),

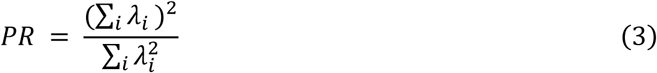

where *λ_i_* denotes the *i*th eigenvalue of the population covariance matrix (Altan, Solla et al. 2021). Second, we quantified the relative orientation of the control and cerebellar-block subspaces using an alignment index (Elsayed, Lara et al. 2016). If *U_C_* and *U_B_* contain the top 15 control and cerebellar-block principal components (PCs), respectively, and *Σ_C_* is the covariance matrix of control activity, alignment was defined as

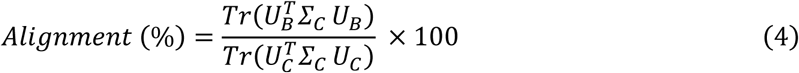

where *Tr*(⋅) denotes the matrix trace. Thus, 100% alignment indicates that the block PCs capture the same control variance as the control PCs, whereas values approaching 0% indicate little overlap. For this analysis, we retained a fixed number of 15 PCs per condition and epoch. In the pre-go epoch, these captured >95% of the variance in both conditions, with cumulative explained variance approaching saturation allowing comparisons between equal-dimensional control and cerebellar-block subspaces. Expected alignment was estimated by projecting control activity onto randomly sampled 15-dimensional subspaces derived from the covariance structure of control activity across the full trial, as previously described (Elsayed, Lara et al. 2016). The alignment deficit was defined as the expected minus observed alignment. Dimensionality and alignment were recomputed for each of the 1,000 trial-balanced resamples. The standard deviation across resamples quantified variability associated with trial selection, and statistical comparisons used the resample-wise differences described below. These analyses were performed both after pooling neurons across monkeys and separately for each monkey. Statistical comparisons were performed on the pooled data. These comparisons therefore quantified the robustness of population-structure differences to trial selection within the recorded neuronal population rather than variability across recording sessions or animals. For dimensionality, within-epoch comparisons were based on the resample-wise block − control PR distribution; for alignment, comparisons were based on the resample-wise expected − observed alignment distribution. Two-sided resampling p-values were calculated as twice the smaller proportion of paired resample-wise differences falling on either side of zero, using a +1 finite-sample correction. To test the hypothesis that cerebellar block-induced changes in population structure were concentrated around preparation and movement initiation, we performed five planned epoch comparisons: pre-go versus each of pre-cue, early movement and movement end, and early movement versus pre-cue and movement end. Additionally, for each measure, we also performed four within-epoch comparisons (block versus control for dimensionality; observed versus expected for alignment). P-values were Benjamini–Hochberg corrected jointly across all nine comparisons, separately for each measure. As a complementary assessment of robustness to neuronal sampling, we constructed fixed target-averaged responses for each neuron and condition by averaging the corresponding responses across the 1,000 trial-balanced resamples. We then generated 1,000 surrogate populations by resampling neurons with replacement, following the population-bootstrap approach of Lara et al. (Lara, Elsayed et al. 2018). Each surrogate population contained the same number of neurons as the original population. Each sampled neuron retained its complete responses across targets, conditions and epochs, and identical neuron indices were used for the control and cerebellar-block conditions across all epochs. PCA, participation ratio, observed alignment and expected alignment were recomputed for each surrogate population. The qualitative effects of cerebellar block on dimensionality and alignment across epochs were consistent with the primary analysis (data not shown).

We next examined population structure in the within-target trial-to-trial variability. For each session, we first applied the stable neural population intersection procedure described earlier and retained only sessions that subsequently met the analysis-specific inclusion criteria (Table 1). We then obtained the single-trial firing rate estimates using the same smoothing, subsampling and normalization procedure as before. Next, for each target *k* and condition *c*, we subtracted the corresponding target-averaged population response from every trial.

Residual activity within each epoch was then arranged as a matrix 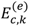, with trial × time-point observations as rows and simultaneously recorded neurons as columns. Here, *E* denotes the residual-activity matrix, while *e*, *c*, and *k* index the epoch, experimental condition, and reach target, respectively. PCA was then performed separately on the control and cerebellar-block residual activity for each target. For residual alignment, we retained the minimum number of control PCs explaining at least 95% of the control residual variance and used the same number of leading cerebellar block PCs. PR and control-to-block alignment were otherwise calculated as above and averaged across available targets. This procedure was repeated for 1,000 trial-balanced resamples, and the median PR and alignment values across resamples were retained as the session-level estimates for subsequent statistical analysis. The same nine-comparison procedure (i.e., five between-epoch and four within-epoch) as mentioned above for the target-averaged analyses was applied to the trial-residual analyses, with Benjamini–Hochberg correction performed separately for dimensionality and alignment.

To determine whether residual misalignment could be explained simply by the altered orientation of the target-averaged population responses, we applied the orthogonal transformation that aligned the target-averaged control and block responses to the control residual activity and recomputed residual alignment. As a rotation control, we repeated the analysis using random orthogonal rotations matched in magnitude to the target-mean transformation.

Effects of the transformations were assessed using linear mixed-effects models of the form

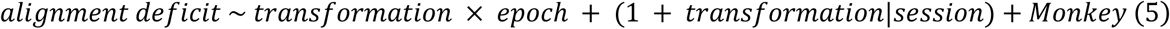

The first compared unadjusted residuals with residuals after target-mean alignment, testing whether altered orientation of the target-averaged population structure accounted for residual misalignment. The second compared target-mean alignment with magnitude-matched random rotations. This comparison tested whether any change produced by target-mean alignment was specific to correcting the change in target-dependent orientation or was non-specific and could be reproduced by a rotation of comparable magnitude.

Finally, to determine whether residual misalignment reflected altered cross-neuron covariance rather than differences in individual-neuron variance, we repeated the analysis after normalizing the residual variance of each neuron. Trial balancing was repeated 1,000 times per session and the median estimate was retained, with sessions serving as the statistical unit. To test the effect of cerebellar block, variance-normalized alignment deficits were compared against zero within each of the four epochs, with Benjamini–Hochberg correction across these comparisons.

### Prediction of movement-related neural activity

To quantify the trial-by-trial predictive relationship between preparatory and movement-related neural states, we used activity from the previously defined pre-go epoch as the predictor and from either the early-movement or movement-end epoch as the response, depending on the analysis. For each session, we first applied the stable neural population intersection procedure described earlier and retained only sessions that subsequently met the analysis-specific inclusion criteria (Table 1). Within these sessions, control and cerebellar-block trials were then balanced across targets as described earlier. The following steps were performed separately for each trial-balanced resample. First, single-trial firing rates were obtained using the same smoothing, normalization and removal of cross-target invariant activity described above. We then averaged activity across time within each epoch, yielding one population activity vector per trial and a trials × neurons matrix for each epoch. PCA was applied separately to the preparatory and movement activity using all balanced trials within each condition, retaining the minimum number of PCs required to explain at least 75% of the variance. This dimensionality reduction limited model complexity relative to the available number of training trials while retaining the dominant population activity patterns.

We then used three-fold cross-validated multivariate ridge regression to predict movement-state PC scores from the corresponding preparatory-state PC scores. Prediction was performed using trials pooled across targets, allowing the analysis to capture both target-dependent relationships and within-target covariation between preparatory and movement-related activity. Normalization, removal of cross-target invariant activity and PCA were performed before cross-validation to obtain stable estimates of the population representations, with cross-validation assessing the predictive relationship between these predefined representations. The ridge parameter was selected independently within each outer training fold using an inner three-fold cross-validation. For each candidate parameter, predictions from the inner validation folds were pooled, and the parameter yielding the lowest prediction error was selected. The model was then refitted to the complete outer training set and evaluated on the held-out trials. Predictions across the three outer folds were pooled to calculate the final cross-validated R^2^. Chance-level performance was estimated by repeating the complete regression procedure after randomly permuting the correspondence between preparatory and movement trials within each condition.

Trial balancing was repeated 1,000 times per session, and the median observed and shuffled R² across resamples were retained as the corresponding session-level estimates, with sessions serving as the statistical unit. Since cerebellar block increased population dimensionality, we ensured that differences in predictive performance could not be attributed simply to differences in model dimensionality. To this end, we repeated the analysis after matching the number of retained PCs between conditions within each epoch. Specifically, for each epoch, we used the smaller of the two condition-specific PC counts required to explain at least 75% of the variance and retained this same number of PCs in both conditions, thereby equalizing model dimensionality without introducing additional low-variance dimensions into the lower-dimensional condition. To assess regional specificity while accounting for the smaller number of S1 recording sessions, we compared the block-related percentage change in R^2^ between S1 and motor cortex using a matched-subsampling test. We repeatedly drew motor-cortical session subsets, without replacement, matched to the number of S1 sessions and computed the median change in R^2^ for each subset (10,000 iterations). The observed median S1 change was then compared with this matched motor-cortical distribution to test whether the reduction in predictive performance was weaker in S1, and a two-sided subsampling p-value was calculated. To directly test whether the effect of cerebellar block differed between early-movement and movement-end prediction, session-level R² values were analyzed using the following linear mixed-effects model:

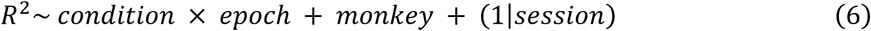

### Dimensionality of the movement-predictive preparatory subspace

To estimate how many optimally oriented dimensions of preparatory activity carried the relationship to early-movement activity, we used reduced-rank regression (RRR) (Izenman 1975, Semedo, Zandvakili et al. 2019, Semedo, Gokcen et al. 2020). RRR identifies a low-dimensional subspace of source activity that is maximally predictive of a target population by constraining the rank of the regression mapping. Semedo et al. used this approach to identify low-dimensional predictive subspaces between simultaneously recorded cortical populations. Here, we applied the same framework across successive epochs within the same neural population, treating pre-go activity as the source and early-movement activity as the target. If this relationship were distributed broadly across preparatory activity, predictive performance would continue to improve across many dimensions; conversely, asymptotic performance at low dimensionality would indicate that the relationship was confined to a restricted preparatory subspace.

We used the same sessions as in the preparatory-to-early-movement prediction analysis (Table 1). For each session and condition, the same preprocessing steps were applied, but RRR was performed directly in the full neural space without the PCA dimensionality reduction used for the prediction analysis. For each trial-balanced resample, let *X* denote the trials × neurons matrix of pre-go activity and *Y* the corresponding matrix of early-movement activity. We used ridge-regularized RRR and estimated the regression matrix for each candidate rank *m* as

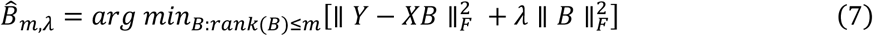

where *λ* controls the strength of ridge regularization, *B* is the regression coefficient matrix and ‖. ‖*_F_* denotes the Frobenius norm. Predictive performance at each rank was estimated using three-fold cross-validation, with *λ* selected independently within each outer training fold using inner three-fold cross-validation. The same outer-fold assignments were used for all candidate ranks and held-out predictions were pooled to calculate cross-validated R^2^.

Chance-level peak R² was estimated by repeating the complete reduced-rank regression procedure after randomly permuting the correspondence between preparatory and early-movement trials within each condition.

To obtain a stable estimate of predictive dimensionality, three-fold cross-validation was repeated 10 times, with random fold assignments for each repeat. For each rank, we calculated the mean R^2^ and its standard error across the 10 repeats. Using the one-standard-error criterion used by Semedo et al. (Semedo, Zandvakili et al. 2019), predictive dimensionality was defined by the smallest interpolated rank at which performance crossed the threshold of one standard error below the peak mean RRR performance. The complete procedure was repeated across 1,000 trial-balanced resamples, and the median predictive dimensionality, peak predictive R² and shuffled peak predictive R² across resamples were retained as session-level estimates for statistical analysis.

### Prediction of behavior

We quantified how well single-trial preparatory activity predicted two kinematic features predominantly shaped by the initial motor command: (i) hand position at peak speed, which captures variability in the initial reach trajectory, and (ii) peak hand speed (Messier and Kalaska 1999, Even-Chen, Sheffer et al. 2019).

We first examined the relationship between preparatory activity and hand position at peak speed. We used the subset of sessions from the preparatory-to-early-movement prediction analysis that contained trials to all eight targets in both conditions (Table 1), thereby ensuring complete directional sampling of the task space used to define the two-dimensional spatial plane. The same preprocessing was applied to the neural data as in the prediction analysis. Following the approach of Even-Chen et al. (Even-Chen, Sheffer et al. 2019), for each trial-balanced resample we obtained the target-averaged preparatory PCs explaining at least 95% of the variance and projected single-trial preparatory activity into this subspace.

We then identified two orthogonal neural axes corresponding to the x- and y-coordinates of the instructed targets using sequential linear regression: the x-axis was fitted first, after which the neural activity was projected into its null space before fitting the y-axis. Together, these axes defined the neural spatial plane. Single-trial hand trajectories were projected onto the plane of the touchscreen, and hand position within this plane was measured at peak speed. We then used three-fold cross-validated linear regression to predict each trial’s hand position from its corresponding preparatory neural coordinates. To determine whether prediction extended to within-target trial-to-trial variability, we repeated the regression separately for each target in sessions with sufficient trials in both conditions for at least five targets (Table 1). We used leave-one-out cross-validation and averaged predictive performance across the available targets.

We next examined peak hand speed. For each trial-balanced resample, we used three-fold cross-validated ridge regression to predict peak hand speed from single-trial preparatory activity in the full neural space, with the ridge parameter selected as in the preparatory-to-early-movement prediction analysis. Predictive performance was quantified from the pooled out-of-fold predictions. The regression weights defined a speed-predictive dimension (Even-Chen, Sheffer et al. 2019). To quantify the fraction of preparatory population variance captured by this dimension, for each cross-validation fold we unit-normalized the regression weights estimated from the training trials and projected the held-out preparatory activity onto the resulting dimension. The out-of-fold projections and corresponding held-out population activity were then pooled across folds to calculate the fraction of preparatory variance captured by the speed-predictive dimension. To assess whether the orientation of the speed-predictive dimension itself was altered during cerebellar block, we refitted the ridge regression using all trials within each condition to obtain a single speed-predictive dimension. Alignment between the unit-normalized control and cerebellar-block weight vectors was then compared with a null distribution obtained by shuffling peak-speed values within each target and repeating the same fitting procedure. Within each trial-balanced resample, a single expected-alignment value was obtained from the shuffled data. The median observed and expected alignments across the 1,000 resamples were retained for each session, and the alignment deficit was defined as expected minus observed alignment. Finally, to control for target-dependent differences in movement speed, we performed leave-one-out cross-validation within each target. In each fold, one trial per available target was held out, and the speed-predictive dimension was estimated using ridge regression on the remaining trials pooled across targets, with the ridge parameter selected using only the training trials. Within each target, a linear regression relating activity along this dimension to peak speed was fitted using the training trials and evaluated on the held-out trial. Predictive performance was quantified from the held-out predictions and averaged across available targets.

As a control for whether the observed effects were specific to preparatory activity, we repeated both prediction analyses using neural activity from −150 to −50 ms relative to peak hand speed (i.e., centered 100 ms before the measured behavioral event), consistent with the expected lead of motor cortical activity over reach kinematics (Ashe and Georgopoulos 1994, Moran and Schwartz 1999), while otherwise applying the same analysis procedures described above. This window could extend before movement onset but was selected to capture movement-related activity at a physiologically relevant temporal lead relative to the measured kinematics. Chance-level performance was estimated by repeating the complete analysis after randomly permuting the trial correspondence between predictor and response variables within each condition (and within target for target-wise analyses), while otherwise retaining the same preprocessing, model-fitting and cross-validation procedures. For both the primary and control analyses, observed and chance-level measures were computed across 1,000 trial-balanced resamples, and the median across resamples was retained as the corresponding session-level estimate for statistical analysis.

### Analysis of behavioral adaptation under cerebellar block

We examined changes in peak hand speed and success rate across trials using the procedure described previously (Sinha, Israely et al. 2025). Briefly, for each target we retained each trial’s original position in the order that it was presented in the trial-block and assigned NaN to trials directed to other targets, thereby generating a blocks × trial-position matrix for each target and condition. At each of the first 20 trial positions, success rate was calculated separately for each target as the proportion of successful trials across available blocks, excluding NaNs. Target-specific success rates were then averaged across the eight targets to obtain the success-rate trajectory for each condition. The trends in control and cerebellar block were used descriptively without inferential statistics. Peak hand speed was organized in the same manner. For each session, target, condition, and trial position, we computed the mean peak speed across available blocks and then normalized both conditions to the mean of the first two available control trial positions for that target. We then took the mean across targets at each trial position, yielding one 20-point sequence per session and condition. For statistical analysis, trials 1–2 were defined as early and trials 11–20 as late, and the mean normalized peak speed was calculated separately for early and late trials for each session. These values were analyzed using a linear mixed-effects model:

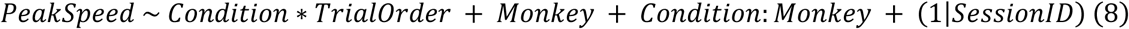

with the condition × trial-order interaction testing whether the change across trial order differed between conditions. Planned comparisons tested the early-to-late change separately within control and cerebellar-block conditions and the control-to-block difference separately for early and late trials. P values were Benjamini–Hochberg corrected across these four comparisons.

### Analysis of neural adaptation under cerebellar block

To determine whether behavioral adaptation was accompanied by a change in preparatory-to-early-movement predictability, we repeated the prediction analysis described above while comparing early and late trials. For this analysis, we used a subset of the sessions included for the earlier prediction analysis in which two early trials (trial-order 1–2) and corresponding target-matched late trials (trial-order >10) were available (Table 1). It is important to note that trial order was defined by the original position of each trial within its trial-block, with unsuccessful trials retained in the numbering but excluded from neural analyses. Thus, early trials corresponded to successful trials at the original trial positions 1–2 rather than the first two successful trials. After completing the same preprocessing and PCA steps as in the prediction analysis above, for each trial-balanced resample, the two early trials and two randomly selected target-matched late trials were held out from the ridge-regression fitting. The ridge parameter was selected by three-fold cross-validation using only the training trials, after which the model was refitted to the complete training set and used to predict the four held-out trials. Prediction error for each held-out trial was quantified as the summed squared error across response dimensions normalized by the total response variance across the training trials. The mean normalized error across the two early trials and, separately, across the two late trials provided the early- and late-trial estimates, respectively. Chance-level error was estimated by repeating the analysis after randomly permuting the correspondence between predictor and response trials, as described above. The complete procedure, including trial balancing, PCA and regression, was repeated 1,000 times for each session and condition, and the median early- and late-trial errors across resamples were retained as the session-level estimates. Session-level errors were analyzed using a linear mixed-effects model:

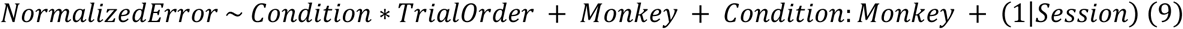

where the condition × trial-order interaction tested whether the change in prediction error from early to late trials differed between conditions. To determine whether the trial-order effect reflected a broader change in predictability during movement, we repeated this analysis to predict activity around peak hand speed (−50 to +50 ms) from activity around movement onset (−50 to +50 ms). Planned comparisons tested the early-to-late change separately within control and cerebellar-block conditions and the control-to-block difference separately for early and late trials, with Benjamini–Hochberg correction across these four comparisons.

To test whether the improvement in preparatory-to-early-movement predictability was accompanied by improved preparatory-state convergence (Churchland, Yu et al. 2010), we performed a complementary within-target state-space analysis. For each condition and trial-balanced resample, each early trial and its target-matched late trial were excluded from subspace estimation, and PCA was performed using only the remaining target-matched reference trials. For the preparatory subspace, normalized neural activity from −900 to 0 ms relative to the go signal was subsampled at 10-ms intervals and concatenated across time and trials, such that each time point from each reference trial constituted one observation and neurons constituted variables. The held-out early and late trials were then projected into this subspace. For each held-out trial, we calculated its Euclidean distance from the mean state of the reference trials separately during the pre-cue (−900 to −800 ms) and pre-go (−100 to 0 ms) windows. Preparatory-state convergence was quantified as:

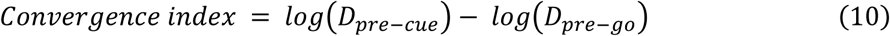

*D_pre_*_−*cue*_ and *D_pre_*_−*go*_ are the trial’s distances from the corresponding target-specific mean states. Thus, positive values indicated that the trial moved closer to the target-specific reference state across the preparatory period, whereas negative values indicated divergence. For each resample, convergence was averaged separately across the two early trials and their two target-matched late trials. The procedure was repeated across 1,000 trial-balanced resamples, and the median early- and late-trial values were retained as the session-level estimates. As a control for whether any early-to-late change reflected a general increase in neural-state convergence rather than a preparation-specific effect, we repeated the same analysis in the movement subspace, quantifying convergence from movement onset to peak hand speed. Session-level convergence values were analyzed using the same linear mixed-effects model as the prediction errors above, with the condition × trial-order interaction testing whether the early-to-late change differed between control and cerebellar block. The same four planned comparisons were applied to the convergence analyses, with Benjamini–Hochberg correction across the four comparisons.

### Preparation-to-movement neural transition

To identify the population dimension associated with the transition from preparation to movement, we trained a linear logistic classifier to distinguish pre-movement from peri-movement neural activity (Kaufman, Seely et al. 2016, Ames, Ryu et al. 2019). We used the same sessions and preprocessing as in the preparatory-to-early-movement prediction analysis (Table 1). For each trial-balanced resample and condition, firing rates sampled every 10 ms from −360 to −180 ms relative to movement onset were labeled as pre-movement activity, whereas those from −120 to +60 ms were labeled as peri-movement activity. Classification accuracy was estimated using three-fold cross-validation, with folds defined at the trial level such that all time points from a given trial remained within the same fold. The classifier was then refitted using all balanced trials, and its unit-normalized weight vector defined the one-dimensional trigger axis.

To estimate the timing of this transition, go-aligned activity from −900 to +500 ms was projected onto the trigger axis for each trial. The projection was baseline-corrected using activity from −900 to −800 ms, and trigger onset was defined as the first time it reached 20% of its peak activity. Rise time was defined as the interval from trigger onset to peak activity. To quantify the trial-by-trial relationship between trigger timing and movement initiation, reaction time was predicted from trigger-onset time using three-fold cross-validated linear regression with the same trial-fold assignments used for classifier validation. Thus, the cross-validated R^2^ quantified the predictive strength. Chance-level predictive R² was estimated by randomly permuting the correspondence between trigger-onset time and reaction time within each condition and repeating the same cross-validated regression.

To assess whether the trigger axis changed orientation during cerebellar block, control-to-block alignment was calculated as the squared cosine similarity between the unit-normalized classifier weight vectors,

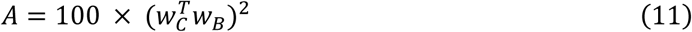

where *w_C_* and *w_B_* are the unit-normalized classifier weight vectors defining the trigger axes during control and cerebellar block, respectively, and *A* denotes control-to-block alignment (%). Thus, 0% indicates orthogonal axes and 100% indicates identical axes. The classifier intercept was excluded because it determines the decision-boundary offset rather than the orientation of the neural population axis. Null trigger axes were generated by randomly permuting the assignment of time bins to the pre- and peri-movement epochs from the control data before refitting the classifier, thereby disrupting their temporal identity while preserving the population activity at each time bin. Within each trial-balanced resample, a single expected-alignment value was obtained from this permutation. The complete procedure was repeated across 1,000 trial-balanced resamples, and the median classification accuracy, trigger onset, rise time, predictive R² for reaction time, chance-level predictive R² for reaction time, and observed and expected alignments were retained as session-level estimates for statistical analyses.

### Computational model of motor-cortical dynamics and movement generation

We adapted the recurrent-network model of motor preparation and movement generation developed by Hennequin and colleagues and subsequently extended within an optimal-control framework (Hennequin, Vogels et al. 2014, Kao, Sadabadi et al. 2021). We generated an ensemble of ten independently instantiated recurrent networks, each comprising 200 threshold-linear units (160 excitatory and 40 inhibitory). The internal state *x* evolved according to the following equation:

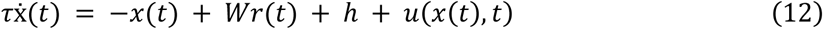

where *r* = max(0, *x*(*t*)), *W* is the stability-optimized recurrent connectivity matrix of the inhibition-stabilized network, constructed following Hennequin et al. (Hennequin, Vogels et al. 2014) and Kao et al. (Kao, Sadabadi et al. 2021) and held fixed across experimental conditions, ℎ is the tonic background input, and *u*(*x*(*t*), *t*) denotes task-dependent inputs that may depend on the current cortical state and time. During preparation, these inputs include a spared target-specific drive, a cerebellar-dependent target-specific state-setting component and a state-dependent corrective-control component, whereas during movement, a common time-dependent movement drive is applied (i.e., trigger signal, see below). The cortical time constant was *τ* = 150 ms. Dynamics were integrated using Euler integration with a 0.2-ms time step and sampled at 1-ms resolution. Firing rates were expressed in model units and were not interpreted as physiological firing rates.

Each network contained eight movement-valid preparatory states *x*_*q*_^∗^, corresponding to eight equally spaced 10-cm radial reaches. Target identity was specified by the preparatory state rather than by a target-specific movement input. At the go signal, preparation-specific inputs were removed, and a common target-independent movement drive was applied. This transient input followed a difference-of-exponentials temporal profile, rising and subsequently decaying during movement execution, as in the original model of Kao et al. (Kao, Sadabadi et al. 2021). A network-specific rank-2 linear readout of excitatory activity generated shoulder and elbow torques,

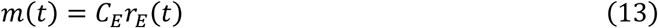

which drove the planar two-link arm used in the original model (Hennequin, Vogels et al. 2014, Kao, Sadabadi et al. 2021). For the observability-Gramian calculation, we defined the full-population readout *C* = [*C*_E_ 0], a 2 × 200 matrix with zero readout weights for inhibitory units. The recurrent connectivity, movement input, motor readout and arm dynamics were identical across targets within each network. Consequently, different movements arose from transient recurrent dynamics initiated from the neural state actually reached at the end of preparation.

### Effective decomposition of cerebellar-dependent preparatory input in the model

We first asked whether weakening the thalamocortical input as formulated by Kao et al. (Kao, Sadabadi et al. 2021) could reproduce the changes in cortical preparatory population geometry observed experimentally. As in their model, the prospective movement cost matrix *Q* was constructed from the observability Gramian *G* of the motor readout *C*:

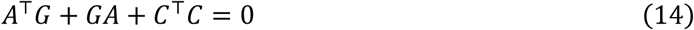

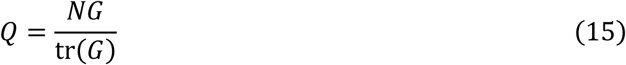

with *A* = *W* − *I*, where *W* is the recurrent connectivity matrix defined above, *I* is the identity matrix and *N* = 200 is the number of neurons. The optimal cost-to-go matrix *P* was obtained by solving the continuous-time algebraic Riccati equation:

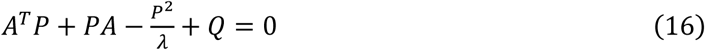

and the state-feedback gain was *L* = *P*/*λ*. The scalar *λ* penalizes control effort, such that increasing *λ* progressively weakens corrective control. We evaluated *λ* = [0.1,0.2,0.5,1,2,5,10,100], together with an exact condition in which the corrective control term was set to zero. The *λ* = 0.1 condition served as the reference for the analyses in Fig. 6a,b.

We selected *λ* = 10 based on an initial timing calibration of the corrective controller and retained this value in the expanded model, in which the median time to achieve a sustained 90% reduction in Q-weighted error was approximately 110 ms, broadly consistent with experimentally reported timescales of motor preparation (Haith, Pakpoor et al. 2016, Lara, Cunningham et al. 2018).

Since weakening corrective control alone did not reproduce the experimentally observed changes in preparatory geometry, we next constructed an effective two-component representation of cerebellar-dependent preparatory input. Conceptually, we constructed alternative preparatory states by partially preserving the original target-dependent geometry while introducing target-related variance along orthogonal neural dimensions. Reversing the normalization and mean-centering allowed us to recover the alternative cortical states in the original network coordinates. These states were then used to define the spared preparatory drive and the cerebellar-dependent inputs responsible for state setting and corrective control. For each network, the movement-valid preparatory states *x_q_*^∗^ defined the desired preparatory configuration. After normalizing each neural dimension by its standard deviation across targets and time points in the deterministic reference simulations during the control condition (500 ms preceding the go signal and −50 to +450 ms relative to movement onset) and removing the across-target mean, we obtained the normalized, mean-centered firing-rate vector *y_q_^C^* for target *q*, which was factorized as:

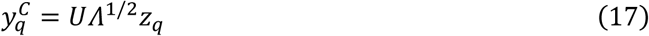

where *U* contains the neural population axes, *Λ* contains their target-related variances and *z_q_* specifies the whitened coordinates of target *q* in the control preparatory neural subspace. With eight centered targets, this target-dependent structure had maximum rank *d* = 7. A family of alternative cortical states representing the native preparatory configuration in the absence of cerebellar-dependent input was constructed as

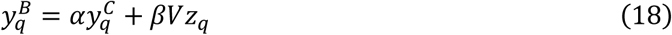

where *V* was a fixed orthonormal *d*-dimensional basis orthogonal to *U*. Thus, *α* controlled preservation of the control target geometry, whereas *β* introduced target-related variance in an orthogonal population basis while preserving the target coordinates *z_q_*. We parameterized *β* as

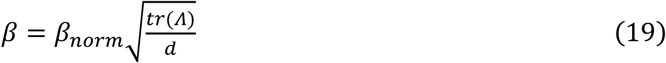

After reversing normalization and mean-centering, the reconstructed vectors were used as internal states, with entries equal to zero replaced by the non-positive part of the corresponding unit’s mean internal state across the movement-valid preparatory states.

Firing rates were obtained by applying the threshold-linear nonlinearity. For each network, a fixed realization of the orthogonal basis was retained across all parameter combinations and subsequent analyses. A single pair of geometry parameters was selected jointly across all ten networks from the fixed grid *α* = [0.1,0.2,0.35,0.5,0.75,1] and *β_norm_* = [0.1,0.25,0.5,0.75,1,1.25]. For every candidate pair, we simulated the resulting preparatory activity and calculated the network-median block-minus-control change in participation ratio (*ΔPR*) and the expected-minus-observed alignment deficit (*D*). Parameter selection minimized the summed squared relative error between these two quantities and their corresponding empirical values:

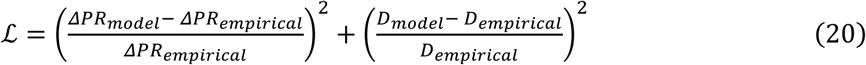

This procedure selected the shared parameters *α* = 0.5 and *β_norm_* = 1.25. No network-specific fitting was performed. Importantly, only the experimentally measured block-minus-control change in preparatory participation ratio and the expected-minus-observed alignment deficit entered this calibration. Movement kinematics, preparatory-to-movement prediction and noise sensitivity were not used for parameter selection.

For each target, let 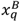 denote the resulting alternative preparatory state. From the cortical dynamics defined above, we expressed the intrinsic cortical vector field, excluding task-dependent inputs, as:

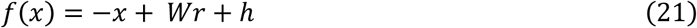

where *r* = *max*(0, *x*) is the firing-rate vector, *W* is the recurrent connectivity matrix and ℎ is the tonic background input, as defined above. The common preparatory input retained under all conditions was

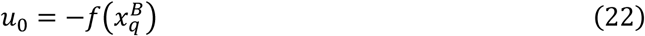

This input is constant throughout preparation for a given target but varies across targets, representing spared target-specific preparatory drive potentially originating from upstream cortical planning networks. Thus, target-dependent preparatory states can still emerge under cerebellar block. The cerebellar-dependent state-setting component was

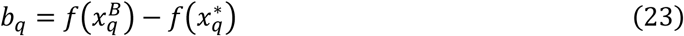

while the corrective control component was

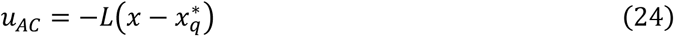

The two model conditions were therefore

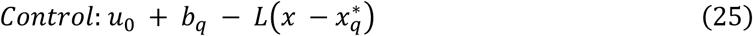

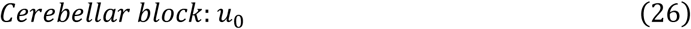

Thus, the spared input establishes the native preparatory state, 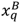, as a fixed point, whereas the state-setting input *b* shifts this fixed point to the movement-valid state, 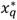. The corrective input counteracts deviations from 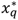 and vanishes when the current cortical state reaches it. This decomposition represents a functional model of cerebellar-dependent input without explicitly modeling its generation within the cerebellum or assuming anatomically separate pathways for state setting and corrective control.

### Analysis of preparatory population structure and movement kinematics in the model

Unless otherwise specified, all simulated trials were included in the subsequently described quantitative model analyses, irrespective of whether the reach successfully acquired the peripheral target. Unlike experimental failures, which may reflect factors unrelated to motor preparation, such as lapses in attention or task engagement, simulated failures arose from the achieved preparatory state evolving through the same deterministic movement generator and arm dynamics, without additional post-go noise (with stochastic variability introduced during preparation, as described below). Restricting analyses to successful simulated reaches could therefore introduce selection bias in control-versus-block comparisons.

Preparatory population geometry in the model was analyzed using the same participation-ratio definition described for the experimental data above. Model activity consisted of trial-averaged native Rectified Linear Unit (ReLU) activity sampled every 10 ms during the final 100 ms before the go signal. Each neural dimension was scaled using a fixed control-reference standard deviation, and the across-target mean was removed separately at each time point. For the calibrated control-versus-block comparison (Extended Data Fig. 5b,c), the minimum number of control PCs explaining at least 95% of preparatory variance was determined separately for each network, and the same dimensionality was used for the block subspace, the control reference denominator and the random-subspace null. Directed alignment quantified the fraction of control preparatory variance captured by the corresponding block PCs relative to that captured by the control PCs themselves. Expected alignment was estimated using covariance-matched random subspaces generated from the corresponding reference covariance (10,000 draws per network for Extended Data Fig. 5c and 1,000 draws per network and effort-penalty level for Fig. 6b). The alignment deficit was defined as expected minus observed alignment in percentage points. For the corrective-control sweep in Fig. 6a,b, participation ratio and alignment were recomputed pairwise at each value of *λ* relative to *λ* = 0.1; for alignment, the common subspace dimensionality was the larger of the two condition-specific minimum PC counts required to explain more than 95% of the variance. At each effort penalty, alignment was calculated by projecting the reference activity at λ = 0.1 onto the corresponding preparatory subspace, using the reference covariance for normalization and the covariance-matched random-subspace comparison.

To assess behavioral consequences, every achieved state at the go signal was passed directly into the frozen movement generator and arm model. Peak hand speed was defined as the maximum Euclidean hand speed of each simulated movement. For each network and condition, peak speed was first averaged within each target and then across the eight targets. The percentage reduction under block was calculated within each network before summarizing across networks.

To compare spatial variability independently of the reduction in movement speed, control and block trials were additionally matched within target according to peak speed. Candidate trial pairs were ordered by their absolute speed mismatch normalized by block speed and greedily matched without replacement if the mismatch was ≤5%. A target was retained if at least five matched trial pairs were available, and a network was included if at least five of eight targets met this criterion. Six of ten networks satisfied these prespecified criteria. For each retained target and condition, hand-position dispersion at peak speed was calculated as the mean Euclidean distance of the matched peak-speed positions from their two-dimensional median position. Target values were then averaged within the network.

For the illustrative panels in Fig. 6d–f, only successful trials, defined as reaches entering the peripheral target margin within 600 ms of the go signal, were displayed. Fig. 6d used network 8 and four successful trials per target and condition sampled without replacement; the displayed realization was selected from five fixed random draws. Fig. 6e,f used network 8, target 6 and the same 15 successful trials per condition selected using fixed spatially stratified random sampling based on peak-speed hand position. The median speed trace in Fig. 6e was computed from these 15 trials, whereas the inset distribution in Fig. 6f used all 30 successful trials per condition. These success-conditioned selections were used only for visualization.

### Trial variability and preparatory-to-movement prediction in the model

To examine robustness of the preparatory-to-movement relationship, we generated 30 independent trials for each of eight targets in each network and condition. Two independent sources of noise were introduced during preparation. Initial-state noise (*s_init_*) was introduced at cue onset as

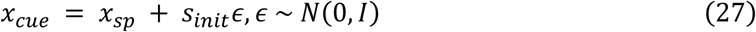

where *x_sp_* is the frozen spontaneous state and *ε* is a 200-dimensional vector of independent standard Gaussian samples. Ongoing temporal noise (*s_temporal_*) was introduced throughout the 500-ms preparatory period according to

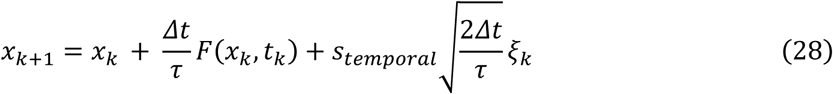

where *F*(*x*, *t*) = −*x* + *W* × max(0, *x*) + ℎ + *u*(*x*, *t*) denotes the complete deterministic preparatory dynamics, as defined in equation (12). *ξ_k_* ∼ *N*(0, *I*) is an independent 200-dimensional standard Gaussian vector at integration step *k*, and *Δt* = 0.2 ms. Dynamics were integrated using Euler–Maruyama integration with the same 0.2-ms time step. Both initial-state and temporal-noise amplitudes were expressed in arbitrary model-state units. Identical standardized noise realizations were used across matched model conditions and noise amplitudes within each network. Both sources of noise were restricted to the preparatory period. Movement-related cortical dynamics evolved deterministically from the state achieved at the go signal, without resetting cortical activity or introducing additional noise.

The primary movement simulations used initial-state and temporal noise amplitudes of 0.10 each. For the noise-sensitivity analyses (Fig. 6g,h), each noise source was independently varied across eight amplitudes (0.05–0.40 in steps of 0.05), while the other was fixed at 0.05. The shared 0.05/0.05 condition was reused in both sweeps, yielding 15 unique noise combinations. All ten networks were evaluated under control and cerebellar block using 30 trials per target across eight targets.

Preparatory-to-early-movement prediction was quantified using the same preprocessing and PCA–ridge-regression framework described for the neural data. Model ReLU rates were sampled at 1-ms resolution and processed using the same Gaussian smoothing, protected-boundary renormalization, normalization and removal of across-target invariant activity.

Preparatory and early-movement activity were averaged over −100 to 0 ms relative to the go signal and 0 to 100 ms relative to movement onset, respectively. As in the experimental data, movement onset was defined independently for each trial as the first 1-ms sample at which hand speed reached 20% of that trial’s peak speed. Within the same prediction framework as used for the experimental data, the ridge penalty was selected from 25 logarithmically spaced values between 10^−8^ and 10^4^ using nested three-fold cross-validation. Chance-level predictive R² was estimated by randomly permuting the trial correspondence between preparatory and early-movement activity and repeating the complete nested cross-validated regression procedure (2,000 permutations per network, condition and noise level). For each network and temporal-noise level, the block-related reduction in prediction was quantified as the difference in cross-validated R² between control and cerebellar block.

## Statistical analysis

Statistical analyses were performed in MATLAB (The MathWorks, Inc.). For analyses involving multiple experimental factors or repeated observations, linear mixed-effects models were used as described for the corresponding analysis above, with the relevant experimental variables and their interactions entered as fixed effects and repeated observations accounted for by the specified grouping factors. Model-specific statistical units and random-effects structures are provided with the corresponding analyses. Fixed effects in linear mixed-effects models were evaluated using F tests with Satterthwaite-adjusted denominator degrees of freedom.

For paired comparisons between control and cerebellar-block conditions at the session level, each session contributed one paired estimate per condition. Unless otherwise specified, session-level descriptive summaries are reported as the median across sessions ± the bootstrap standard error of the median, estimated from 10,000 resamples of sessions with replacement. For neuron-level summaries, the s.e. of the median was similarly estimated by bootstrap resampling neurons with replacement (10,000 iterations). For block-related changes reported separately by monkey, the same procedure was applied within each monkey. For inferential comparisons, the normality of the paired session-wise differences was assessed using the Anderson-Darling test. Normally distributed differences were evaluated using a two-sided paired t-test. Otherwise, a two-sided Wilcoxon signed-rank test was used. Session-level observations from both monkeys were pooled for these comparisons. Given that only two animals were studied, these inferential tests characterize effects across the recorded sessions rather than population-level variability across animals. Individual session values and monkey-specific summary statistics are shown throughout the figures to visualize the consistency of effects within and across animals.

Where multiple comparisons constituted a common family of tests, p-values were adjusted using the Benjamini–Hochberg procedure (Benjamini and Hochberg 1995) to control the false discovery rate at q = 0.05. When session-level measures were compared across multiple trial epochs, an omnibus Friedman test was used, followed by pairwise planned comparisons with Benjamini–Hochberg correction where applicable. Unless otherwise stated, all statistical tests were two-sided, and statistical significance was defined as p < 0.05. Exact p values are reported to three decimal places, with values below 0.001 reported as p < 0.001. F and *χ*^2^ statistics are reported to two decimal places; F values below 0.01 are reported as F < 0.01. Satterthwaite-adjusted denominator degrees of freedom are reported to one decimal place.

For the computational-model related analyses, the independently instantiated networks constituted the statistical units. Unless otherwise specified, model summaries are reported as the median across networks ± the bootstrap standard error of the median obtained from 10,000 whole-network resamples. For paired model comparisons, normality of the network-wise paired differences was assessed using the Anderson–Darling test, followed by a two-sided paired t-test when normality was not rejected and a two-sided Wilcoxon signed-rank test otherwise. For Fig. 6a and Fig. 6b, each of the eight non-reference corrective-control conditions was compared with *λ* = 0.1, with Benjamini–Hochberg correction applied separately across the eight comparisons within each panel. The control-versus-block comparisons of peak hand speed and speed-matched hand-position dispersion, together with the calibration-target comparisons in Extended Data Fig. 5b,c, were treated as distinct planned comparisons and were not subjected to a common multiple-comparison correction. For Fig. 6g, noise-dependent changes in control predictive R² were evaluated using separate Friedman tests across the eight initial-state and temporal-noise levels. For Fig. 6h, control and cerebellar-block R² were compared at each temporal-noise level using paired tests across the ten networks, following the normality-based procedure described above. P values were Benjamini–Hochberg corrected across the eight comparisons. To summarize the block-related reduction across temporal-noise levels, we calculated the median of the eight paired block-minus-control R² differences within each network and reported the mean ± s.e.m. of these medians across the ten networks.

### Use of generative AI

OpenAI ChatGPT was used during manuscript preparation as an assistive tool for language editing, organization and refinement of the main text and Methods. OpenAI Codex was additionally used to assist with implementation, debugging, organization and reproducibility checks of the computational modelling code and figure-generation pipeline. All AI-assisted code, analyses and text were critically reviewed and independently verified by the authors. The authors take full responsibility for the scientific content, analyses, interpretation and final text of the manuscript.

## Data availability

The data supporting the findings of this study are available from the corresponding authors upon request. Source data underlying the figures are available at https://github.com/NirvikNU/Cerebellum_motor_preparation.

## Code availability

Custom MATLAB scripts used for data preprocessing, analysis and figure generation are available from the corresponding authors upon request. Code for the reduced-rank regression analysis was adapted for use with our data structure from the publicly available communication-subspace repository (https://github.com/joao-semedo/communication-subspace) of Semedo et al. (Semedo, Zandvakili et al. 2019). Code for computing the alignment index was likewise adapted from the publicly available repository (https://github.com/gamaleldin/rand_subspaces) of Elsayed et al. (Elsayed, Lara et al. 2016). The computational modeling framework was adapted from Kao et al. (Kao, Sadabadi et al. 2021), whose original implementation is publicly available at https://github.com/hennequin-lab/optimal-preparation. Our extension of this model is publicly available at https://github.com/NirvikNU/cerebellar-preparatory-dynamics-model. The associated methodological details and model-development pipeline are publicly available at https://nirviksinha.notion.site/Cerebellar-Contributions-to-Cortical-Preparatory-Dynamics-Model-Publication-Documentation-40226c94be3081e78c1dec482828cc37.

## Acknowledgements

The authors thank Ora Ben Harosh and Sharon Israely of the Edmond and Lily Safra Center for Brain Sciences, Hebrew University of Jerusalem, Jerusalem, Israel and Henn Kramer Yancu of the Israel Institute of Technology, Haifa, Israel, for contributing to the training and surgical procedures of the monkeys used in this study.

## Author Information

These authors jointly supervised the work: Yifat Prut, Jonathan Kadmon, Julius P.A. Dewald

## Contributions

Y.P. and N.S. conceived the study. N.S. designed the experiments under the supervision of Y.P. and J.P.A.D. N.S., Y.P., and R.H. performed the surgical procedures. N.S. trained the experimental animals under the supervision of Y.P. N.S. collected and analyzed the data under the supervision of Y.P., J.K., M.P.N. and J.P.A.D. N.S. drafted the manuscript under the supervision of Y.P. with inputs from J.K., M.P.N. and J.P.A.D. All authors reviewed and approved the final manuscript.

---

**Extended Data Fig. 1.**
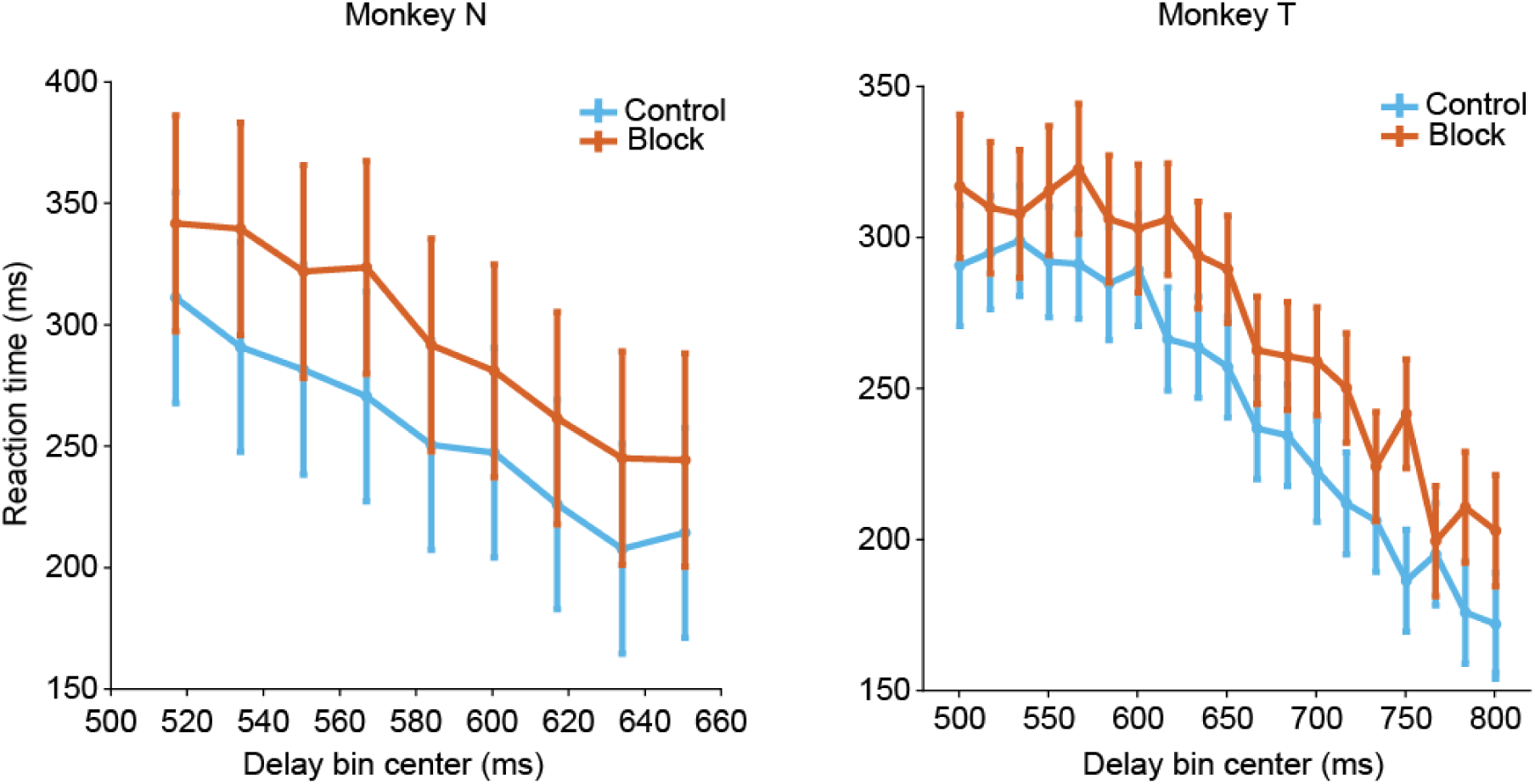
Effect of preparatory delay duration on reaction time during cerebellar block. Reaction time across cue-to-go delay bins for monkeys N and T during control (blue) and cerebellar block (orange; monkey N: *n* = 19,842 control and 7,549 cerebellar-block trials from 82 sessions; monkey T: *n* = 25,991 control and 10,109 cerebellar-block trials from 83 sessions). Lines show model-estimated means and error bars indicate model-based s.e. Reaction time decreased with increasing delay (F(17, 47887.0) = 38.53, p < 0.001), whereas the effect of cerebellar block did not vary with delay duration (condition × delay-bin interaction, F(17, 48218.0) = 0.83, p = 0.654).

**Extended Data Fig. 2.**
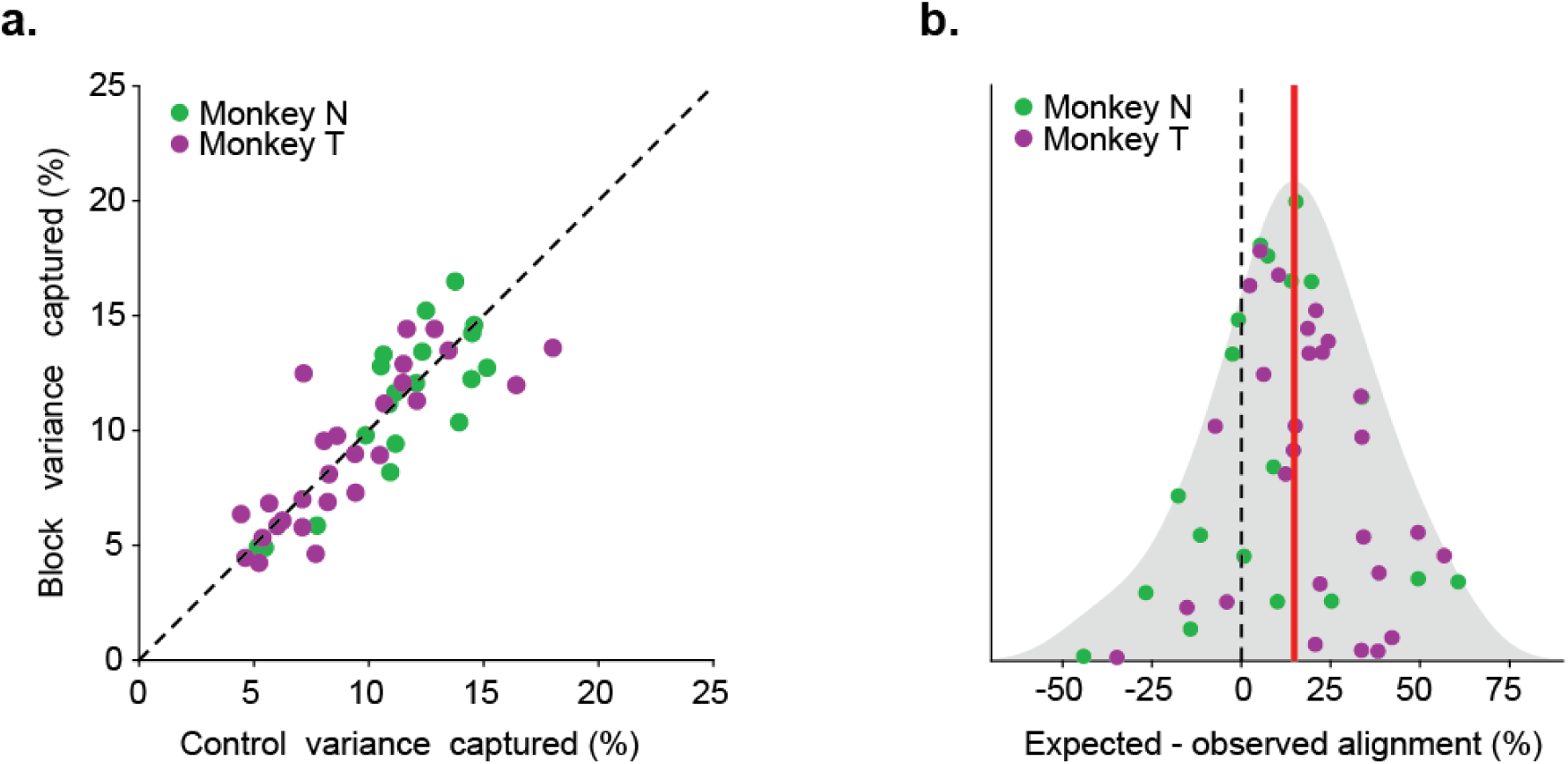
Cerebellar block alters the orientation of the speed-predictive preparatory dimension without changing its captured variance. **a,** Fraction of preparatory population variance captured by the speed-predictive dimension during control versus cerebellar block across sessions. The speed-predictive dimension was defined by the ridge-regression weights relating preparatory activity to peak hand speed. The dashed line indicates unity. **b,** Alignment deficit (expected − observed alignment) between the control and cerebellar-block speed-predictive dimensions. Expected alignment was estimated by shuffling peak-speed values within targets. Positive values indicate greater control-to-block misalignment than expected. Gray shading shows the distribution across sessions, the red line indicates the pooled median and the dashed line indicates zero. In **a** and **b**, green and purple circles indicate individual sessions from monkeys N and T, respectively (*n* = 19 and 27 sessions).

**Extended Data Fig. 3.**
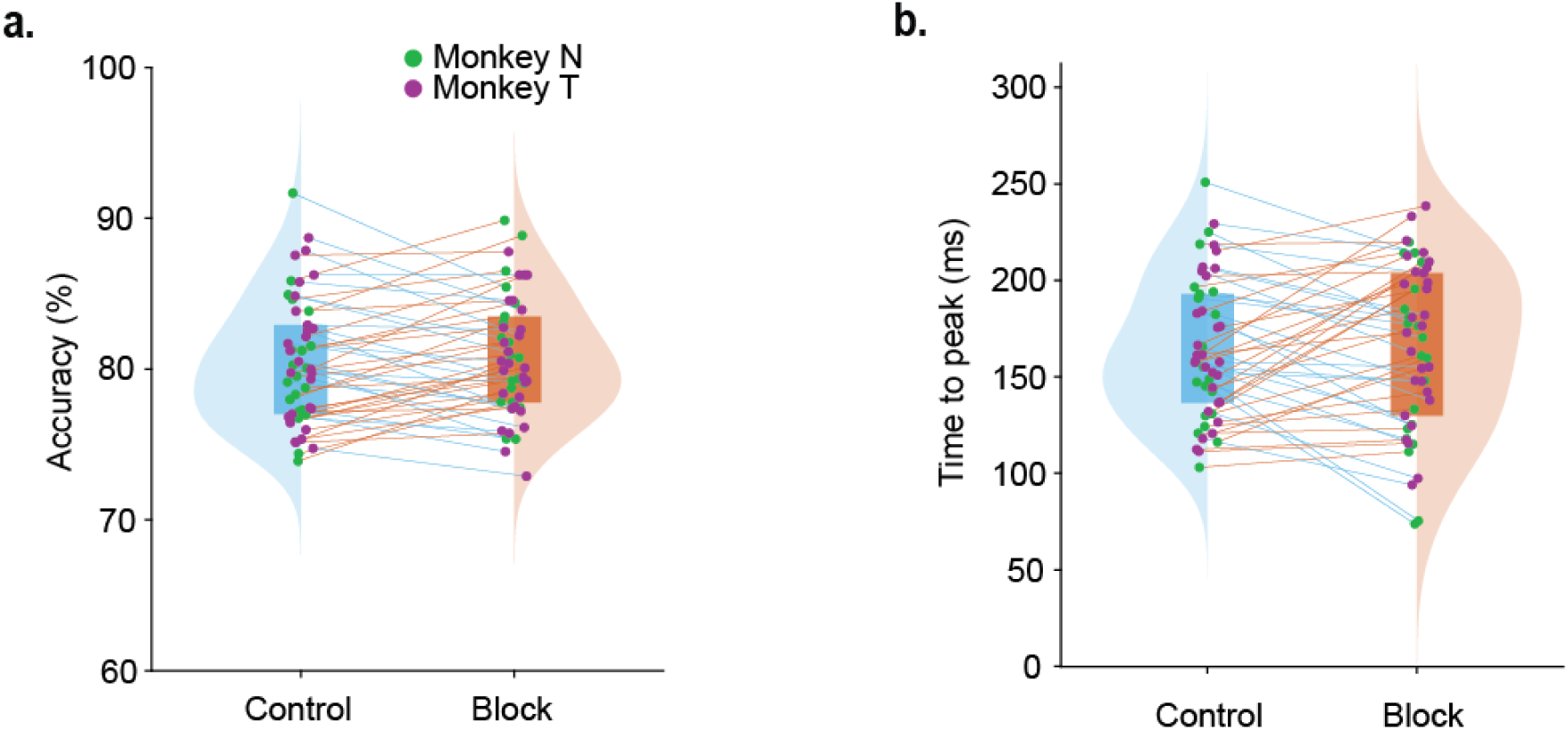
Effect of cerebellar block on preparation-to-movement neural trigger. **a,** Cross-validated accuracy of the trigger dimension in distinguishing pre- from peri-movement neural population activity during control and cerebellar block. **b,** Time taken for activity projected onto the trigger dimension to rise from trigger onset to its peak value during control and cerebellar block. For **a** and **b**, green and purple circles indicate individual sessions from monkeys N and T, respectively (*n* = 21 and 29 sessions); lines connect paired condition values, with line color indicating the condition with the higher value, shaded distributions show kernel-density estimates and rectangles indicate the interquartile range.

**Extended Data Fig. 4.**
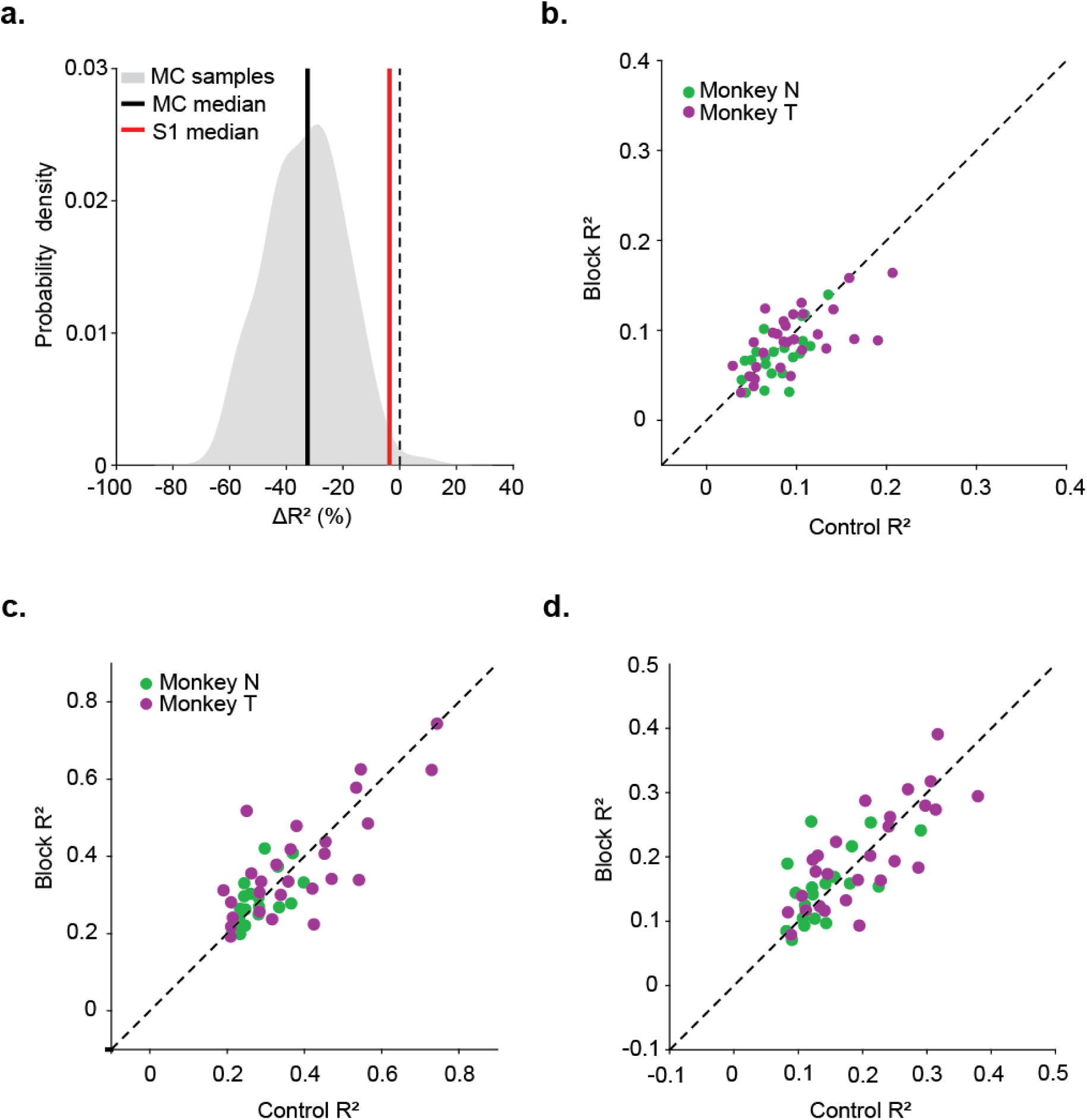
Cerebellar block produces predictive impairments in a cortical-area- and time-specific manner. **a,** Regional specificity of the reduction in preparatory-to-early-movement prediction. Gray shading shows the distribution of median block-related percentage change in cross-validated R² obtained from 10,000 motor-cortical session subsets matched in size to the S1 session count; black and red lines indicate the median motor-cortical and observed S1 effects, respectively, and the dashed line indicates zero. **b,** Cross-validated R² for prediction of movement-end activity from preparatory activity during control versus cerebellar block. **c,** Cross-validated R² for prediction of hand position at peak speed from movement-period neural activity measured from −150 to −50 ms relative to peak hand speed. **d,** Cross-validated R² for prediction of peak hand speed from neural activity during the same pre-peak movement-period window. In **b–d**, green and purple circles indicate individual sessions from monkeys N and T, respectively, and dashed lines indicate unity. In **a**, the motor-cortical distribution was generated from n = 21 and 29 available sessions from monkeys N and T, respectively, with subsamples matched to the n = 4 and 3 S1 sessions. **b** includes the same motor-cortical sessions as in **a**. **c** and **d** include n = 19 and 27 motor-cortical sessions from monkeys N and T, respectively. Noise-floor R² was −0.14 ± 0.01 during both control and cerebellar block for movement-end neural prediction (**b**), −0.11 ± 0.01 and −0.10 ± 0.01 during control and cerebellar block, respectively, for movement-period prediction of hand position (**c**), and −0.11 ± 0.004 and −0.10 ± 0.004 for movement-period prediction of peak hand speed (**d**) (median ± s.e. across sessions). S1: primary somatosensory cortex.

**Extended Data Fig. 5.**
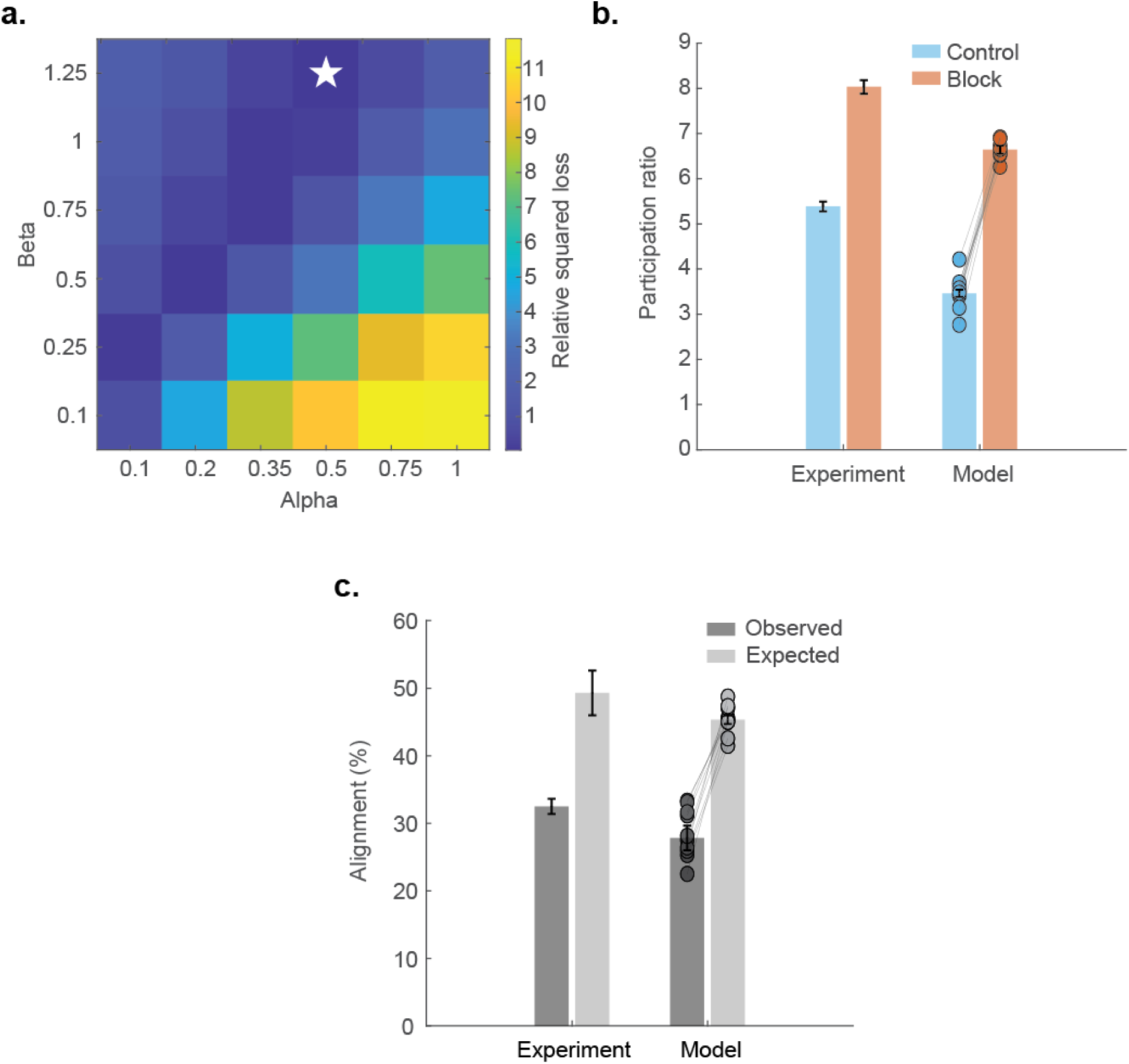
Calibration of the state-setting component of cerebello-thalamocortical inputs. **a,** Calibration of the native cortical preparatory-state geometry (i.e. the simulated cerebellar block condition) used in the extended model. A single parameter pair shared across all ten networks was selected from a fixed 6 × 6 grid of *α* and normalized *β* values, which respectively controlled retention of the control target-dependent geometry and the addition of target-related variance in an orthogonal population basis. The heatmap depicts the calibration loss for each parameter pair, computed from the squared relative deviations of the model block − control participation-ratio change and expected − observed alignment deficit from their corresponding experimental values. The minimum-loss solution, indicated in the figure using a white star, was *α* = 0.5 and *β_norm_* = 1.25, and this single pair was subsequently fixed across all networks. **b,** Preparatory participation ratio measured experimentally during control and cerebellar block and in the corresponding simulated conditions using the expanded model. **c,** Observed and covariance-matched expected alignment in the experimental data and model. In **b, c**, model points summarize *n* = 10 independent networks as median ± s.e.; experimental error bars retain the uncertainty estimates from the corresponding empirical analysis. The experimental dimensionality and alignment effects in **b, c** were used for the calibration in **a** and therefore constitute calibration targets rather than independent model validation.

