## Supplementary figures for "Cerebellar shaping of motor cortical preparatory states underlies predictive control of movement"

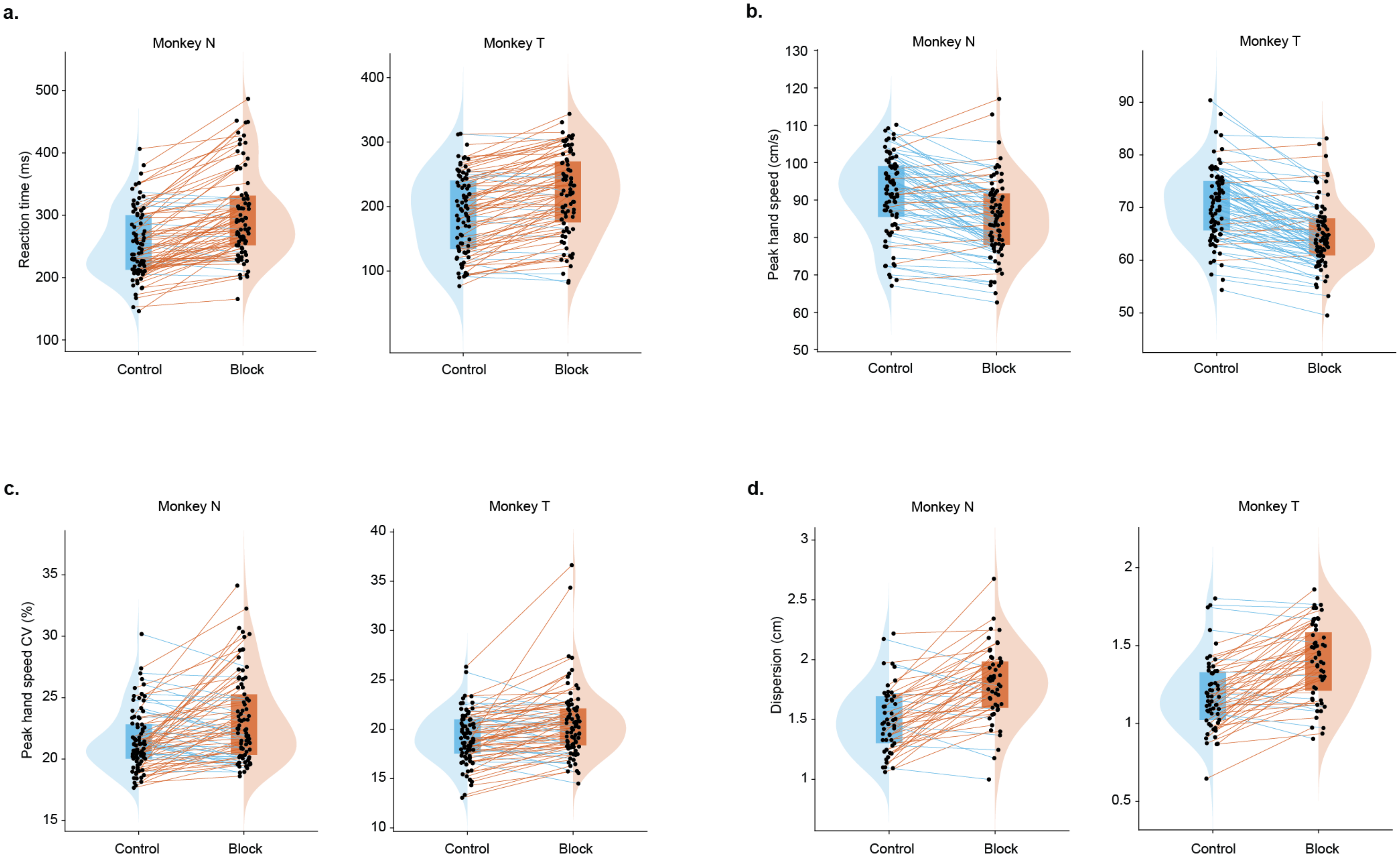

a.
Monkey N
Reaction time (ms)
500
400
300
200
100
Control
Block
Monkey T
400
300
200
100
Control
Block
b.
Monkey N
Peak hand speed (cm/s)
130
120
110
100
90
80
70
60
50
Control
Block
Monkey T
90
80
70
60
50
Control
Block
c.
Monkey N
Peak hand speed CV (%)
35
30
25
20
15
Control
Block
Monkey T
40
35
30
25
20
15
10
Control
Block
d.
Monkey N
Dispersion (cm)
3
2.5
2
1.5
1
Control
Block
Monkey T
2
1.5
1
0.5
Control
Block


1

**Supplementary Fig. 1 | Session-wise effects of cerebellar block on reach initiation and early movement kinematics.** **a,** Reaction time. **b,** Peak hand speed. **c,** Coefficient of variation (CV) of peak hand speed. **d,** Dispersion of hand position at peak speed. Each panel shows paired control and cerebellar-block values for individual sessions in monkeys N and T (monkey N, $n = 82$ sessions; monkey T, $n = 83$ sessions). For d, control and cerebellar-block trials were matched within each target and session for peak hand speed (within 5%; see Methods). Black dots denote individual sessions and lines connect paired values; orange lines indicate block > control and blue lines indicate control > block. Shaded distributions show kernel-density estimates and filled rectangles indicate the interquartile range.

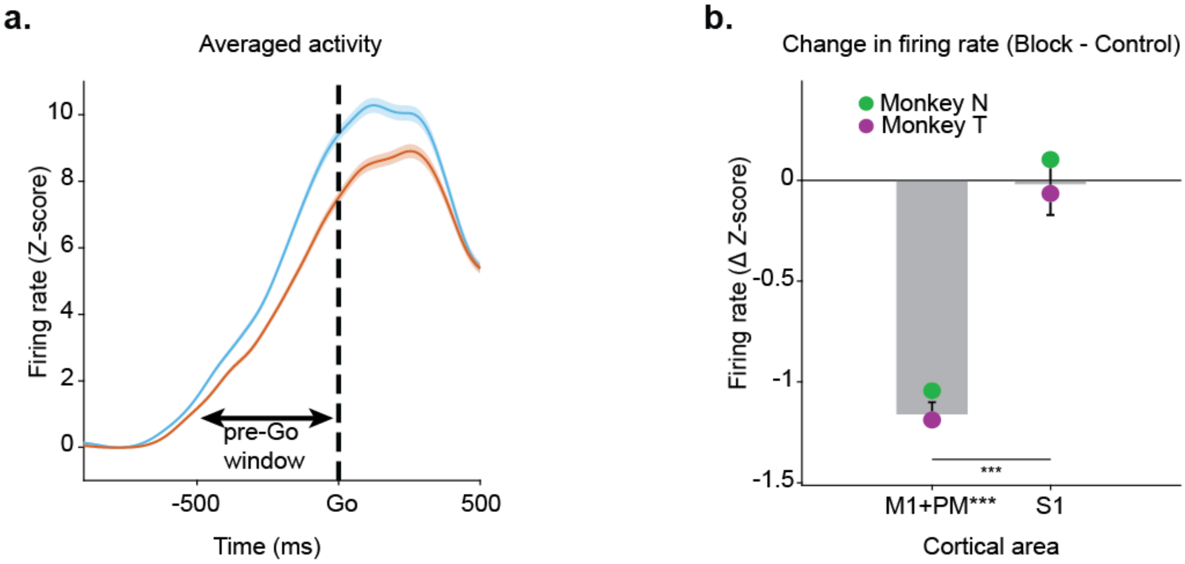



**Supplementary Fig. 2 | Cerebellar block suppresses preparatory firing across the motor cortical population. a,** Median go-aligned normalized firing rate across all recorded motor cortical neurons, irrespective of directional tuning, pooled across both monkeys and all eight reach targets ($n = 4,872$ neurons), during control (blue) and cerebellar block (orange). Traces were Gaussian-smoothed with a 50-ms window solely for visualization and shading denotes s.e.; the arrow indicates the −500-to-0-ms pre-go window used for statistical comparison. **b,** Median block − control difference in normalized firing rate during the pre-go window for motor cortex (M1 + PM) and primary somatosensory cortex (S1). Neuron counts were $n = 1,048$ and 3,824 for M1 + PM, and $n = 229$ and 425 for S1, in monkeys N and T, respectively. Error bars indicate s.e., and colored circles indicate monkey-specific medians (green, monkey N; purple, monkey T). Asterisks appended to cortical area labels indicate comparisons against zero. Cerebellar block reduced preparatory firing in the motor cortex ($p < 0.001$) but not in S1 ($p = 0.544$). The block-induced change differed significantly between motor cortex and S1 (***$p < 0.001$). M1: Primary motor cortex; PM: Premotor cortex; S1: Primary somatosensory cortex.

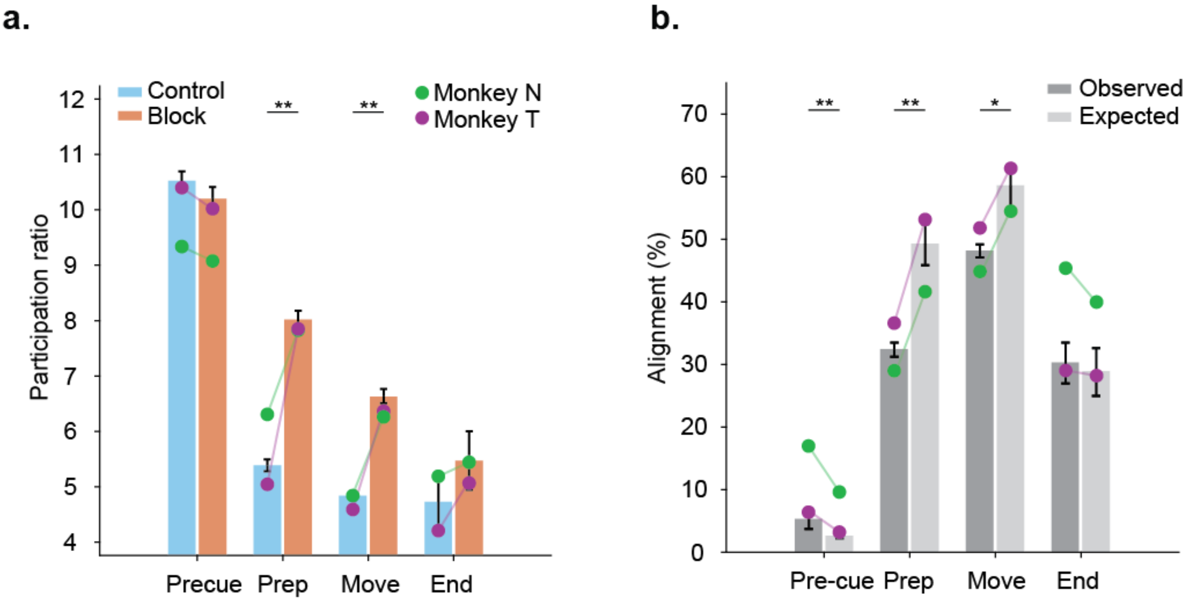


**Supplementary Fig. 3 | Condition-specific motor cortical population dimensionality and alignment across trial epochs. a,** Median effective dimensionality, quantified using the participation ratio, during control (blue) and cerebellar block (orange). **b,** Median observed control-to-block alignment (dark gray) and expected alignment from random subspaces (light gray). In **a**, **b**, error bars indicate s.d. across trial-balanced resamples from the data pooled across both monkeys, and green and purple circles show medians for monkeys N and T, respectively. Analyses included $n = 1,048$ and 3,824 motor cortical neurons from monkeys N and T, respectively. Asterisks indicate control-versus-block comparisons in **a** and observed-versus-expected comparisons in **b**, evaluated separately within each epoch. Statistical comparisons used two-sided resampling tests with Benjamini–Hochberg correction. Only significant comparisons are shown. *$p < 0.05$; **$p < 0.01$.

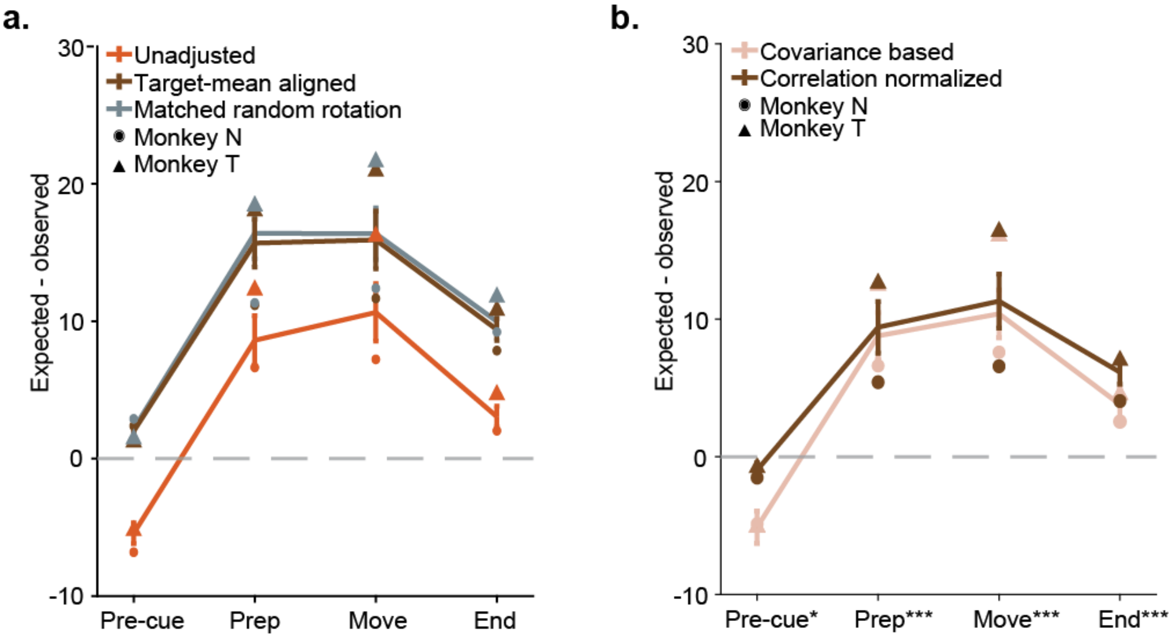


**Supplementary Fig. 4 | Residual population misalignment is not explained by changes in target-mean orientation or differences in single-neuron variability. a,** Median alignment deficit (expected − observed alignment) of within-target residual activity across trials before adjustment (unadjusted), after applying the transformation that aligned the target-averaged control and cerebellar-block responses (target-mean aligned), and after applying magnitude-matched random rotations (see Methods). Target-mean alignment increased the residual alignment deficit (transformation effect: $F(1, 189.9) = 55.53$, $p < 0.001$), with no transformation × epoch interaction ($F(3, 197.0) = 1.15$, $p = 0.329$; compare the brown and orange traces). However, the deficit after target-mean alignment did not differ from that produced by a magnitude-matched random rotation (transformation effect: $F(1, 202.2) = 0.80$, $p = 0.371$; transformation × epoch interaction: $F(3, 203.1) = 0.02$, $p = 0.995$), indicating that the effect of target-mean alignment was nonspecific and consistent with applying a rotation of comparable magnitude (compare the brown and gray traces). **b,** Median residual alignment deficit calculated after neuron-wise normalization of residual variance (correlation normalized). Asterisks appended to epoch labels indicate comparisons of the variance-normalized alignment deficit against zero; p values were Benjamini–Hochberg corrected. Only significant comparisons against zero are shown. The covariance-based trace and corresponding monkey-specific values are shown for reference only. In **a**, **b**, error bars indicate s.e. across sessions; circles and triangles indicate median estimates for monkeys N and T, respectively ($n$ = 11 and 14 sessions).

Dashed lines indicate zero; positive values indicate greater control-to-block misalignment than expected. *$p < 0.05$; ***$p < 0.001$.

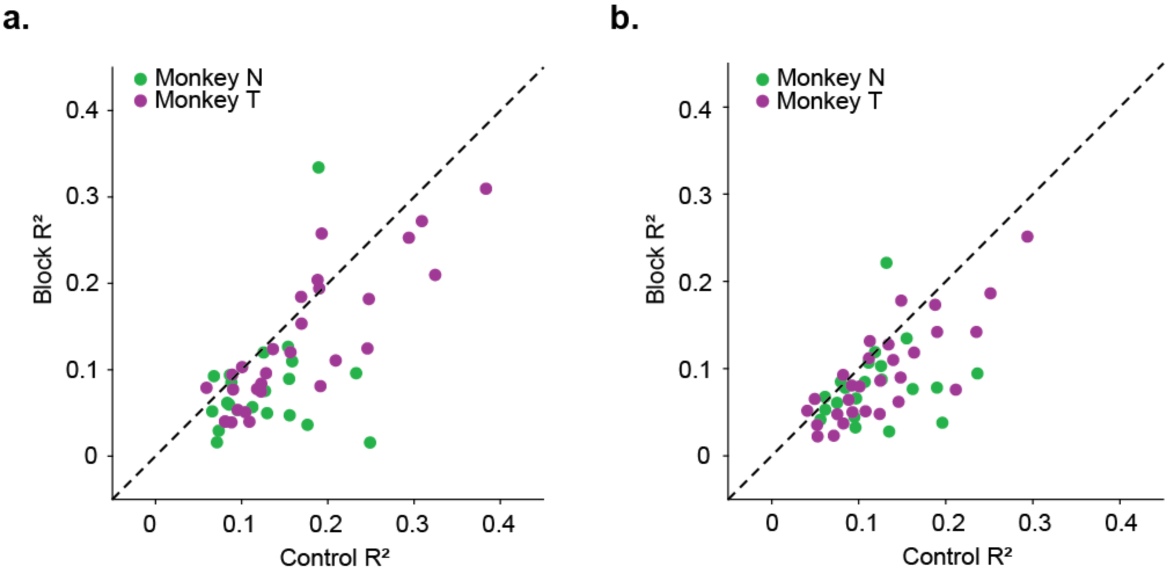


**Supplementary Fig. 5 | Reduced preparatory-to-early-movement prediction is robust to regression model dimensionality. a,** Cross-validated $R^2$ during control versus cerebellar block after matching the number of retained PCs between conditions separately for each epoch. The noise-floor $R^2$ was $-0.13 \pm 0.01$ during both control and cerebellar block (median ± s.e. across sessions). **b,** Peak cross-validated $R^2$ from reduced-rank regression using the full neural space during control versus cerebellar block. The noise-floor $R^2$ was $-0.11 \pm 0.01$ during both control and cerebellar block (median ± s.e. across sessions). Green and purple circles indicate individual sessions from monkeys N and T, respectively ($n$ = 21 and 29 sessions); dashed lines indicate unity.

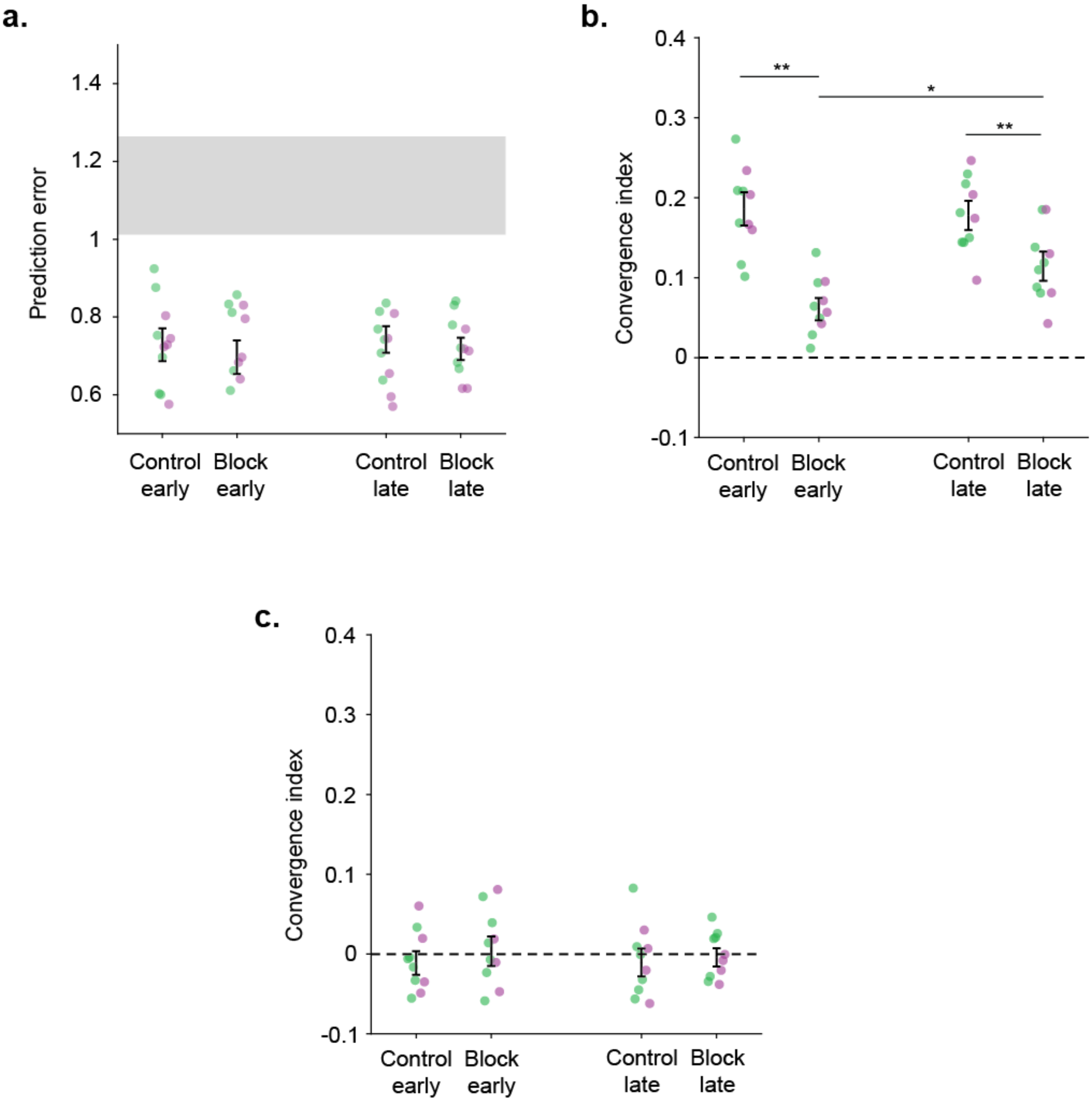


**Supplementary Fig. 6 | Preparatory-state convergence and movement-period control analyses.** **a,** Median error for predicting activity around peak hand speed from activity around movement onset for held-out early (trials 1–2) and target-matched late (trial-order >10) trials during control and cerebellar block; conventions as in Fig. 5f. Linear mixed-effects model showed no effect of condition ($F(1, 33.0) = 0.29$, $p = 0.594$), trial order ($F(1, 33.0) = 0.16$, $p = 0.695$) or condition × trial-order interaction ($F(1, 33.0) = 0.12$, $p = 0.732$). **b,** Median preparatory-state convergence for held-out early and late trials during control and cerebellar block. Convergence quantifies the change in distance toward the target-specific reference state from the pre-cue to the pre-go period; positive values indicate convergence and negative values divergence. Green and purple circles indicate individual sessions from monkeys N and T, respectively ($n = 6$ and 4 sessions); error bars show s.e. The dashed line indicates zero convergence. **c,** Median convergence from movement onset to peak hand speed for held-out early and late trials during control and cerebellar block; conventions as in **b**. For **c**, linear mixed-effects model showed no effect of condition ($F(1, 30.0) = 1.56$, $p = 0.221$), trial order ($F(1, 30.0) < 0.01$, $p = 0.988$) or condition × trial-order interaction ($F(1, 30.0) = 0.19$, $p = 0.668$). Horizontal bars indicate pairwise comparisons after Benjamini–Hochberg correction. Only significant comparisons are shown. *$p < 0.05$; **$p < 0.01$; ***$p < 0.001$.
